# A time-resolved single-nucleus analysis of the whole-organism transcriptional response to a high-lipid meal

**DOI:** 10.64898/2026.11.29.768088

**Authors:** Catherine E. Brown, Michelle Biederman, Colin R. Lickwar, Meredith H. Wilson, John F. Rawls, Steven A. Farber

## Abstract

Diets high in saturated fats are strongly linked with metabolic and cardiovascular diseases, yet the immediate cell-type-specific transcriptional responses to a meal remain poorly understood. Here we utilize whole-animal single-nucleus RNA-seq of zebrafish larvae to describe a high-lipid feeding time course. We find a robust transcriptional program is initiated within just 15 minutes of feeding across diverse tissues that, for some cells, precedes lipid accumulation. Across the 4 h time course, cellular responses are stratified into direct, cell-autonomous actions that implicate localized mTOR and PPAR signaling, and rapid non-cell-autonomous programs. Leveraging this single-nucleus resolution alongside prior bulk tissue data, we map nutrient-specific pathways and define a specialized role for the transcription factor Creb3l3 in regulating enterocyte lipid trafficking. This whole-vertebrate atlas provides a highly-resolved spatial and temporal framework for understanding how an entire organism dynamically coordinates its cellular machinery in response to dietary stimuli.

## INTRODUCTION

Metabolic diseases (e.g. cardiovascular disease, atherosclerosis, obesity, and diabetes) impose significant worldwide mortality^1^, incur substantial health costs^2^ and are strongly linked to diets high in saturated fats^3–6^. While the correlation between lipids and disease is well-established, and some of the underlying pathophysiology are known^7–9^, the exact transcriptional and organ-specific cellular responses to individual macronutrients have not been comprehensively mapped in any vertebrate. Further, several fundamental gaps in our understanding of systemic lipid metabolism persist. These include: the animal-wide, coordinated transcriptional response to dietary lipid; the precise transport mechanisms and biophysical processes that mediate the transport of dietary lipids into intestinal enterocytes^10–13^; the specific cytosolic proteins that route intracellular lipid traffic^14^; the regulatory machinery governing the assembly and size of intestinal lipoproteins^15,16^; and the direct pathways through which gut microbiota or their products modulate lipid absorption^17,18^. Resolving these mechanistically distinct processes remains the focus of laboratories worldwide, with profound implications for managing highly prevalent metabolic conditions.

As a first step to address these challenging knowledge gaps, we developed a comprehensive single-nucleus RNA-seq (snRNA-seq) atlas of zebrafish larvae at 6 days post-fertilization (dpf) that describes the acute transcriptional response following the animal’s first meal of chicken egg yolk, a high-lipid meal (HLM; ∼40% saturated fat). snRNA-seq was selected because it is shown to provide similar cell-type-specific results as single-cell RNA-seq (scRNA-seq)^19,20^ while capturing rare and difficult to dissociate cell types with minimal processing allowing for precise sampling times^21,22^. In addition, snRNA-seq captures nascent transcription, and more faithfully represents downregulation of transcripts^23^. These properties make it superior for describing transcriptional dynamics over short timepoints. The zebrafish larva’s small size for a vertebrate (∼46 µg dry weight^24^ at 6 dpf; ∼300K cells) makes it an optimal model for whole-vertebrate snRNA-seq experiments. Further, extensive prior work has established that much of the cell and molecular biology of lipid metabolism in zebrafish is conserved with humans^25–29^.

Consuming a HLM requires a coordinated physiological response across the entire organism to handle this nutrient influx. In prior studies, we and others have established that incubation of larvae in liquid emulsion of chicken egg yolk is an effective method to feed larval zebrafish a HLM^29–31^. Within half an hour of feeding, the lipid travels through the oral, pharyngeal, and esophageal regions to reach the intestine^32^. Here, intestinal enterocytes absorb luminal lipids and traffic them to the ER where they are remodeled and packaged into specialized lipoproteins (chylomicrons) before being secreted into the lymph and transported throughout the body^25^. Lipid arrives in the liver between 2 and 4 h after feeding begins^29^, where it can be metabolized for energy, used to synthesize metabolically active compounds, or repackaged into very low density lipoproteins (VLDL) for circulation to the rest of the body through the plasma. Finally, after 4 to 6 h dietary lipids accumulate in peripheral tissues and other organs (e.g. pancreas)^29^. As lipids transfer through the digestive organs and are distributed throughout the body, different cell types likely have unique requirements to handle this lipid influx. These nutrient stimuli trigger a complex cascade of cellular transcriptional events throughout an organism^33^, which has historically been difficult to comprehensively resolve at single-cell resolution^34^.

Dietary lipid consumption impacts a multitude of cell types within vertebrates. In the context of a HLM, low-throughput measurements, such as immunolabelling, *in situ* hybridization, and qPCR have been used for targeted measurements of specific proteins and RNAs^35–54^. Bulk RNA-seq experiments have been run to better capture the full array of RNA changes within a tissue, but they lose the cell-type-specificity of the response^35,55,56^. Recently, single-cell RNA-seq (scRNA-seq) has been deployed to look at long-term high-lipid feeding in specific tissues^57,58^, but it has not been used to characterize the acute transcriptional response of a HLM within every cell of an animal.

Several of the genes best known to be induced by a HLM throughout vertebrates are apolipoprotein genes, such as *apoa4* and *apoe*^35,37,39–54,59–61^. While the function of ApoA4 is still debated and its precise regulatory landscape is unclear, one transcription factor (TF) known to enhance both of these genes following a HLM is Creb3l3 (also known as CREBH in mice)^56,62,63^. Intriguingly, blocking lipoprotein production inhibits the release of Creb3l3 from the ER and activation of downstream targets^35,63^. While Creb3l3 activation in the intestine and liver after a HLM has been described, we still do not fully understand the activation signal or its full list of gene targets^1,56,63–69^.

Here we report a rapid HLM feeding protocol that was coupled with snRNA-seq, to generate a whole-vertebrate snRNA-seq atlas that comprehensively characterizes the transcriptional response of 182,394 zebrafish nuclei to a HLM using a time course containing unfed and feedings of 15 min, 30 min, 1 h, 2 h, and 4 h. Early transcriptional changes that occur in as little as 15 min were identified. We also mined existing bulk RNA-seq data for HLM-specific differentially expressed genes and cross-referenced them to our snRNA-seq atlas, providing computational evidence that anterior enterocytes are a critical cell type for the HLM-specific responses controlled by Creb3l3. Overall, this whole-vertebrate snRNA-seq atlas resolves the transcriptional dynamics of a HLM and distinguishes between direct and signaling-controlled meal responses.

## MATERIALS AND METHODS

### Zebrafish husbandry

Zebrafish (*Danio rerio*) were obtained from the wild-type AB strain, which were bred and raised in the fish facility at the Carnegie Institution, Department of Embryology and Johns Hopkins University using protocols approved by the Carnegie Institution Department of Embryology Animal Care and Use Committee (Protocol #139). Breeding tanks were located in a 27°C room with a 14/10h light/dark cycle. For the BODIPY-C16 feeding assay, wild type parents from AB breeding stocks were in-tank crossed and allowed to naturally spawn overnight. For snRNA-seq, different AB breeding stocks were outcrossed in small groups of 4-6 and allowed to naturally spawn following gate removal in the morning. Embryos were collected the following morning and raised to 6 days post fertilization (dpf) in petri dishes of embryo medium (EM)^70^ in a 28.5°C incubator.

For breeding stocks, exogenous food was provided starting at 5.5 dpf. Larvae were fed with GEMMA Micro 75 3x daily until 14 dpf, GEMMA Micro 150 3x daily + Artemia 1x daily from 15 – 42 dpf and then ∼3.5% body weight GEMMA Micro 500 1x daily supplemented once a week with Artemia. The nutritional content of GEMMA Micro (Skretting) is: Protein 59%; Lipids 14%; Fiber 0.2%; Ash 14%; Phosphorus 1.3%; Calcium 1.5%; Sodium 0.7%; Vitamin A 23000 IU/kg; Vitamin D3 2800 IU/kg; Vitamin C 1000 mg/kg; Vitamin E 400 mg/kg.

### Resuspension of BODIPY-C16 in EtOH

A stock of BODIPY-C16 (Thermo Fisher Scientific Inc., Cat# D3821) was stored in suspension of 1:1 chloroform:methanol (2 mL, 0.5 mg/mL) at -80°C. For all feedings, the BODIPY-C16 suspension was left to evaporate overnight in a dark ventilated space, or evaporated under a stream of nitrogen gas, followed by resuspension in 10 µl of 100% EtOH.

### BODIPY-C16 egg yolk feeding imaging assays

The fluorescent lipid feeding protocol was modified from that described in Otis and Farber, 2016^30^ to accommodate the rapid timepoints needed for the snRNA-seq. Previously unfed 6 dpf larvae were fed by submersion in 700 µL of a EM solution with 5% chicken egg yolk (v/v) (EY) and 2 µg/mL BODIPY-C16 within round-bottom polypropylene culture tubes (4-10 larvae/tube). Anesthetized control animals were incubated in 700 µL of the fluorescent EY solution along with 3 mM tricaine methanesulfonate (MESAB pH 7.9; EMD OmniPur, Cat# 9010)^71^. Anesthetized fish were checked for a heartbeat at the end of the feed to ensure they were alive. Each tube was placed in a 29°C shaking incubator at 30 rpm for 15 min, 30 min, 1 h, or 2 h. After removal from the incubator, larvae were then washed 3 times in ice-chilled EM using baskets made from 1 cm sections of a 5 mL syringe with 400 µm nylon mesh attached using ethylene vinyl acetate hot glue and a 24 well dish, live-mounted onto a chilled glass microscope slide, and temporarily immobilized with a small amount of chilled 3% methyl cellulose (Sigma-Aldrich, Cat# M0387) for fluorescence microscopy and imaging. Imaging was performed on Zeiss Axiozoom V16 microscope equipped with a Zeiss PlanNeoFluar Z 1x/0.25 FWD56mm objective, AxioCam MRm camera using ZenBlue version 2.5 software. Images were captured at 32x magnification with an acquisition region of interest (ROI) set to 1388x288 pixels for 75 ms, 50 ms, 20 ms, and 5 ms exposure with a GFP filter (Zeiss 38 H filter set: Excitation 470/40 nm, Dichroic 495 nm, Emission 525/50 nm) and 10 ms brightfield exposure and saved as 16-bit images.

### Fluorescence intensity quantification

BODIPY-C16 fluorescence intensity was quantified using Fiji/ImageJ^72^. Integrated density of the fluorescence in the 5 ms exposure images was measured from a 465 x 210 pixel ROI, with the forward edge centered on the otolith. Average integrated density values for anesthetized controls at each timepoint were subtracted from each experimental value at each timepoint. Means of background-subtracted fluorescence in fed fish at each timepoint were compared to the mean fluorescence of unfed control samples using the Welch two sample t-test with Bonferroni correction for multiple comparisons.

### BODIPY-C16 egg yolk feeding and screening for snRNA-seq

Prior to each experiment, 6 dpf larvae were anesthetized with MESAB and screened to remove larvae with any remaining endogenous yolk or developmental defects. Larvae were allowed to recover from anesthesia in room-temperature EM. All larvae were fed within approximately the same 2 h period of the day (10:00AM-12:00PM). For fed samples, 30 larvae were submersed in 700 µL of 5% EY (v/v) and 2 µg/mL BODIPY-C16 in EM in a polypropylene culture tube and was placed in a 29°C shaking incubator at 30 rpm for 15 min, 30 min, 1 h, 2 h, or 4 h (2 h feeding + 2 h chase in EM). For unfed controls, 30 larvae were submersed in 700 µL of EM in a polypropylene culture tube that was placed in a 29°C shaking incubator at 30 rpm for 30 min. After removal from the incubator, larvae were rinsed 3x with ice-cold EM in the same baskets as above and placed in a chilled glass 9-well plate for visual screening using a Nikon SMZ1500 microscope with HR Plan Apo 1 × WD 54 objective with a GFP filter. At each fed timepoint, 15 of the fed larvae that screened positive for fluorescent lipid consumption per sample were transferred immediately to a chilled 1 mL Dounce Tissue Grinder (Wheaton Cat#357538) and placed on ice for further processing. For the unfed timepoint, 15 fish per sample were selected at random from the 9-well plate.

### Nuclei lysis, washing, and recovery

All steps were performed in a 4°C cold room with samples on ice or in an iced cold block. Excess EM was removed from the Dounce with a glass wide-bore pipet, after which the Dounce was returned to ice. 150 µL of chilled lysis buffer (10mM Tris-HCL pH 7.4, 10 mM NaCl, 3 mM MgCl2, 0.025% Nonidet P40 substitute in nanopure H2O (npH2O)) was added to the sample. Larvae were homogenized 10x using the loose glass pestle and 10x using the tight glass pestle (both pestles are included with the Dounce) and returned to ice. An additional 150 µL of chilled lysis buffer was added, and then the sample and lysis buffer were transferred to a low-bind 1.5 mL microcentrifuge tube in a cold block on ice using a 1000 µL wide-bore pipette tip and gently mixed by pipetting 5x or until cells were completely suspended without introducing bubbles. The cells were lysed on ice for 9 min (starting from the initial addition of lysis buffer). Following lysis, 1200 µL of the nuclei wash and resuspension buffer (1X PBS, 2% BSA, 0.2U/µL RNase inhibitor, in npH2O) was added using a 1000 µL regular-bore pipette tip and was gently mixed by pipetting 5x. The lysed cell suspension was centrifuged in a microcentrifuge at 500G for 10 min at 4°C. The supernatant was removed using a 1000 µL pipette without disrupting the pellet. 1000 µL nuclei wash and resuspension buffer was added using a regular-bore pipette tip and gently pipetted 10x to resuspend the pellet. Debris was removed by passing through a 70 μm Flowmi Tip Strainer (SP-Bel-Art, Cat# H13680-70) on a 1000 µL pipette. The nuclei suspension was centrifuged again at 500G for 10 min at 4°C. The supernatant was removed using a 1000 µL pipette without disrupting the pellet. 800 µL nuclei wash and resuspension buffer was added using a regular-bore pipette tip and gently pipetted 10x to resuspend the remaining nuclei pellet. Debris was further removed by passing through a 40 μm Flowmi Tip Strainer (SP-Bel-Art, Cat# H13680-40) on a 1000 µL pipette, into a fresh low-bind 1.5 mL microcentrifuge tube. The washed and filtered nuclei suspension was centrifuged at 500G for 10 min at 4°C. The supernatant was carefully removed without disrupting the pellet using a 1000 µL pipette. 25 µL of nuclei wash and resuspension buffer with 10 µg/mL DAPI was added using a 200 µL regular-bore pipette tip to achieve a target concentration of 700-1,200 nuclei/μL and at least 90% single nuclei. The mix was gently pipetted 10x or until nuclei were completely resuspended. The nuclei suspension was allowed to rest to dissipate potentially accumulated bubbles prior to checks for quality and concentration.

### Nuclei quality and concentration

10 µL of the final nuclei suspension was transferred to a Countess II (automated cell counter) disposable chamber slide (Invitrogen, Cat# C10283) with a depth of 100 µm. Nuclei quality and concentration were assessed by imaging on a Nikon E800 fluorescent microscope at 100x magnification (10x eyepiece and 10x objective), LED fluorescence intensity power of 24%, and 10 ms exposure. Nuclei concentration was determined by automated counting of a 1.3154 mm x 1.3154 mm area (2048x2048 pixels/image x 0.6424µm/pixel = 1.3154 mm x 1.3154 mm) using Metamorph version 7.10.3.27a software using the following settings: standard area = 15, size >4 µm^2^, circularity 0.5 to1.00, image scaling = Lo% 0.67% and Hi% 0.0023%, 16-bit images calibrated to 0.6423 µm/pixel. The masking thresholds of images were manually calibrated for each image based on the computed count and size of an obvious doublet in the sample, if available. The conversion factor for nuclei concentration per µL = 5.78 x number of objects per image (1.3154 mm x 1.3154 mm x 0.1 mm = 0.173 mm^3^/image = 0.173 µL/image = 1 µL/0.173µL = 5.78). The final nuclei concentration was based on the average concentration of 3 images per sample.

### Single-nuclei sequencing, library creation, and quality control

Single-nuclei droplet barcoding was done in accordance with 10X Genomics manufacturer’s protocol (CG000204 Rev D) using Chromium Next GEM Single Cell 3’ Kit v3.1 (10X Genomics, Cat# PN1000128), Chromium Next GEM Chip G Single Cell Kit (10X Genomics, Cat# PN1000127), Single Index Kit TT Set A (10X Genomics, Cat# PN1000213). cDNA was quantified using Qubit Fluorimeter v3 and Qubit dsDNA Quantification Assay Kit (Thermo Fisher, Cat# Q32850), and the Agilent High Sensitivity DNA Kit (Agilent, Cat# 5067-4626) on the 2100 Bioanalyzer System. Reads were sequenced using Illumina NextSeq500 using 28x91 bp reads with 8 base indexing. Average coverage per sample was ∼25,000 reads per cell (nucleus). Read mapping to zebrafish reference transcriptome GRCz11.Ensembl.103, cell calling, and quality control were performed by CellRangerv7.0.1.

### snRNA-seq quality control and clustering

Samples were processed and integrated using the Seurat v4.3 R package^73^ in accordance with the Seurat v4.3 “Fast integration using reciprocal PCA (RPCA)” vignette^74^, with some modifications. In short, for each sample, the barcodes.tsv.gz, features.tsv.gz, matrix.mtx.gz outputs generated by CellRanger v7.0.1 were used to create a Seurat object. Each sample was independently filtered to exclude nuclei with greater than 25% mitochondrial genes, less than 200 genes per nucleus, greater than median + 3x median absolute distributions (MAD) of genes per nucleus, and greater than median + 3x MAD of unique molecular identifiers (UMI) per nucleus^75^. We chose somewhat lenient QC parameters due to the high heterogeneity of cell types within an entire animal that may be expressing a widely different number of genes and possibly a widely different number of UMIs per cell type. Samples were independently normalized via the default “LogNormalize” function and the default 2000 variable features (genes) were selected from each. Integration of all samples was completed in accordance with the Seurat clustering and integration guidelines^76^. The default 2000 integration features were selected from repeatedly variable features from all samples. Each sample was independently scaled according to the default parameters and principal component analysis (PCA) was performed on each. Integration anchors were identified using the integration features as anchors and reciprocal PCA (RPCA) reduction, followed by integration of the sample data. The integrated data was then scaled, which incorporated a linear model to regress out the percent mitochondrial reads and number of UMIs, which would remove technical variation that may be a result of coverage (UMIs) or mitochondrial contamination. The number of statistically significant principal components (PCs) of the integrated data was found to be 173, by JackStraw score^77^, using 1:200 dimensions (Sup Fig 1A). PCA of the integrated data was calculated using 173 PCs as the “npcs” parameter. A uniform manifold approximation and projection (UMAP) was produced using a PCA reduction and 1:173 dimensions. Nearest neighbors were calculated using PCA reduction and 1:173 dimensions as parameters. Clusters were identified from integrated data using a resolution of 20.

### Differential abundance

Testing for differences in nuclei cell type abundance between feeding timepoints (conditions) was conducted using the Propeller^78^ function of the Speckle v1.2.0 R package, which uses a modified ANOVA to test for significant differences between groups. Nuclei sample and cluster information for each sample was extracted from the integrated Seurat object of the data. The cell type proportions were calculated for each sample and transformed using the logit transformation, and the Benjamini-Hochberg method^79^ was used to correct for multiple testing.

### Guided de novo cluster annotation

Computationally-predicted annotations were calculated by reference mapping our data to the other available zebrafish larval single-cell and single-nuclei atlases^80–85^ using the Seurat v4.3 R package^73^ according to the Seurat “Mapping and annotating query datasets”^86^. Due to lack of concordance in reference predictions and varying levels of transferred annotation specificity, we completed *de novo* annotations*. De novo* annotations were initially determined by finding the top 20 markers per cluster using the Seurat v4.3 R package “FindAllMarkers” command with parameters: “only.pos = TRUE, min.pct = 0.25, logfc.threshold = 0.25”. Marker genes for each cluster were manually researched using ZFIN.org^87^, as well as online zebrafish single cell atlas browsers (UCSC^80^, Zebrahub^81^, Daniocell^82^, and Zebrafish Cell landscape 2.0^83^) to find previously published expression data regarding location and cell types associated with each gene. A hierarchical cluster tree was calculated using the “PlotClusterTree” command in Seuratv4.3 and plotted using the “plot.phylo” command from the Ape v5.7-1 R package^88^ to refine cluster annotations by grouping clusters by similarity. Manual annotations were then refined by comparison to computationally-predicted cluster annotations and the associated predicted annotation projection scores. Clusters were provided with new numbers in order of position in the hierarchical cluster tree and were later manually organized into higher organizational levels: cell types, tissues, and systems.

### In situ hybridization

Wholemount RNA *in situ* hybridization was performed as previously described by Thisse and Thisse, 2008^89^. In short, probe sequences of ∼400-800 bp were designed for each gene. cDNA sequences were synthesized by Twist Biosciences and were amplified by PCR. Sequence PCR products were TOPO^®^ cloned into pCRII (*agxtb, amy2al2(zgc:91237), cbp1, CR848047.1, ctsbb, ctsl.1, pcxb, tat*; Invitrogen, Cat# 450640) and PCR4 vectors (*epdl2, papss2a*; Invitrogen, Cat# 450030), and then used to produce sense and antisense digoxigenin-labeled riboprobes (Roche, Cat# 11277073910 and Cat# 11093274910). Probes were hybridized to fixed 6 dpf unfed zebrafish larvae. Two experiments were performed for each probe set. See Supplemental Table 4 for probe sequences and number of larvae per gene. Larvae were mounted in 100% glycerol and imaged using a Nikon SMZ1500 microscope with HR Plan Apo 1 × WD 54 objective, Infinity 3 Lumenera camera, and Infinity Analyze 6.5 software or a Nikon E800 microscope with a 20 X/0.75 Plan Apo Nikon objective and Canon EOS T3 camera using EOS Utility image acquisition software. Images were adjusted for contrast and brightness in Fiji/ImageJ^72^. Matched sense and anti-sense images were adjusted identically.

### Cell cycle scoring

The Seurat v5.1.0^90^ CellCycleScoring function was used to assign S and G2M phase scores to every nucleus with the following lists of genes that were published in Sur *et al.* 2023^82^. S phase; *mcm5, pcna, tyms, mcm7, mcm4, rrm1, unga, ungb, gins2, mcm6, cdca7a, dtl, prim1, uhrf1, si:dkey-185e18.7, gmnn, hells, ccne2, cdc6, rfc2, polr1b, nasp, rad51ap1, wdr76, slbp, ubr7, pold3, msh2, atad2, rad51, rrm2, cdc45, exo1, tipin, dscc1, blm, usp1, pola1, chaf1b, mrpl36, e2f8*. G2M phase; *cdk1, ube2c, birc5a, birc5b, top2a, tpx2, cks2, nuf2, mki67, tacc3, cenpf, smc4, ckap4, kif11, si:ch211-69g19.2, hmgb2b, hmgb2a, ndc80, cks1b, tmpoa, tmpob, ccnb2, ckap2l, aurkb, bub1, anp32e, tubb4b, gtse1, kif20ba, kif20bb, jpt1a, jpt1b, cdc20, ttk, cdc25b, cdc25d, kif2c, rangap1b, ncapd2, dlgap5, cdca8, si:ch211-244o22.2, ect2, kif23, hmmr, aurka, anln, lbr, ckap5, cenpe, ctcf, nek2, g2e3, gas2l3, cbx5, selenoh*. Scores are shown in Sup Fig 3A,B. Nuclei were assigned to S phase if the S phase score was greater than or equal to 0.1 and greater than or equal to the G2M score. Nuclei were assigned to G2M phase if the G2M phase score was greater than or equal to 0.1 and greater than the S phase score. All other nuclei were assigned to G1 phase. To check for changes in proportion of these phases over the course of the feeding, Propellor^78^ was used with default settings. This was run for each cluster in our data with the following inputs; clusters = Cell cycle phase, sample = Orig.ident, and group = condition. Clusters were identified as changing if the Benjamini-Hochberg adjusted p-value^79^ for one or more of the cell cycle phases was ≤ 0.05.

### Differential expression

Expression for each cluster was aggregated by sample using the Seurat v5.1.0 R package^90^ command “AggregateExpression” to pseudobulk expression per the Seurat vignette “Differential expression testing – Perform DE analysis after pseudobulking”^91^. DE analysis was completed for each cluster using the DESeq2_1.42.1 R package^92^ with the following function and parameters: “DESeq(dds, test = "LRT", useT = TRUE, minmu = 1e-6, minReplicatesForReplace = Inf, reduced = ∼1)”. The design parameter was “∼condition” (timepoint). Two versions of this analysis were run with differing inputs. All feeding timepoints and the unfed control were used as inputs for the likelihood ratio test (LRT)^93^ analysis; while the pairwise comparisons were between each feeding timepoint vs. the unfed control. Genes were called as significant if their Benjamini-Hochberg adjusted p-value^79^ was ≤0.05.

### LRT response group identification

A differentially expressed gene (DEG), and the cluster in which it is identified, are denoted a DEG:cluster pair. The LRT DEG:cluster pairs were hierarchically clustered based on expression patterns across the samples by the Euclidean distance metric in pheatmap v1.0.13^94^. The cuttree_rows parameter was set to 6, and each resulting group was identified as a response group. Increasing the number of groups to 7 split a cohesive group so 6 groups were used. Response groups were named based on the visually identified expression pattern.

### Kyoto Encyclopedia of Genes and Genomes (KEGG) Pathway and Gene Ontology (GO) term analysis

DE genes from each identified response group from LRT DE analysis were grouped together with duplicate genes removed. Genes from these groupings were examined for KEGG or GO pathway enrichment using the clusterProfiler^95^ v4.12.6 R package as well as org.Dr.eg.db^96^ v3.19.1 with the “compareCluster” command and either “fun = ‘enrichKEGG’” or “fun = ‘enrichGO’” argument. For KEGG analysis, gene symbols were converted to Entrez IDs using the “bitr” command from the clusterProfiler package.

### Reanalysis of published RNA-seq for high- and low-lipid feeds

Bulk RNA-seq data of dissected gut tissue (intestine, liver, and pancreas) from Zeituni *et al.* 2016^35^ was pulled from supplementary files in the Gene Expression Omnibus (GEO), accession number GSE87704. Genes with multiple transcripts log_2_ fold change were averaged and this average and the lowest Benjamini-Hochberg adjusted p-value were used to represent each gene. Significant genes were defined by adjusted p-values ≤0.05 and log_2_ fold change values less than 1 or greater than 1. Clustering of DEG’s log_2_ fold change values significantly differential in at least one comparison was done using Cluster 3.0^97^ with average linkage and uncentered correlation. Zebrafish transcription factors were identified using AnimalTFDB V4^98^ (https://guolab.wchscu.cn/AnimalTFDB4/) and limited to genes also defined as significant in Zetuni *et al*. 2016^35^ Supplemental Table 1.

### DE analysis of previously published creb3l3 mutant bulk RNA-seq

Bulk RNA-seq data was obtained from Sweeney, *et al*. 2025^56^ supplemental data and directly from the authors. Samples included high-fat feeding of 6 dpf wild-type (WT) and *creb3l3a^c802/c802^*;*creb3l3b^c803/c803^* mutant larvae. Differential expression testing was performed using the DESeq2 v1.42.1 R package^92^ with the command “DESeq(dds, test = "LRT", reduced = ∼ diet)” and a design of “∼ diet + genotype”.

### Creb3l3 prospective target expression region calling

Clusters with consistently-detectable *creb3l3* expression were defined as those with an average expression of ≥ 0.2 transcripts per 10,000 (TP10K) for *creb3l3a* and/or *creb3l3b*. This threshold was based upon the expression profile of both paralogs across all clusters (Fig 6B). *creb3l3b* expression is detected in more clusters than *creb3l3a*. Genes were called as expressed in a region if they had ≥ 0.2 TP10K in at least one cluster that had both *creb3l3* paralogs (3 EnteroAnte clusters) or just *creb3l3b* (5 additional clusters). All other targets were identified as only in non-*creb3l3*-expressing clusters.

## RESULTS

### HLM consumption is detectable after 15 min of feeding and increases in quantity over time

To investigate the initial transcriptional response of a HLM within every cell type of a whole zebrafish larva, it was first necessary to confirm that we could quickly and confidently assess whether the larvae had eaten in the short feeding timepoints (15 min and 30 min). After feeding by immersing the larvae in a solution of 5% chicken egg yolk (EY) meal including a fluorescent lipid tracer (BODIPY-C16)^29,35,56^, an optimized rinsing and screening protocol was developed that could be executed in under 5 min. Briefly, fed larvae were rapidly washed in baskets, transferred to a glass dish, and then visually screened for the accumulation of ingested BODIPY-C16 in the digestive tract. In initial validation experiments, rinsed larvae were imaged and fluorescence intensity was quantified. Fed larvae were compared to unfed controls (immersed and incubated in embryo media; EM) and to larvae that had been immersed in the feeding solution but anesthetized to the point that they were unable to swallow (using 3mM tricaine methanesulfonate)). The anesthetic group was used to control for residual EY fluorescence associated with the larvae but not present in the digestive tract^99^. At each timepoint, larvae consumed a significant amount of fluorescent food (p < 0.05), relative to unfed and anesthetized controls (Fig 1A,B). Except for the 2 h timepoint, each condition exhibited a low variance in fluorescence values, suggesting an upper limit to the amount of food that the larvae can consume in a short time. For the 2 h timepoint, the variance was much greater (Levene’s test p=1.058*10^-14^), possibly due to variation in both the initial hunger level of individual larvae and the rate at which larvae reach satiety when fed ad libitum^100^. These data reveal significant increases in gut (combined lumen and intestinal epithelium) fluorescence, with low variance, at the shortest timepoint (15 min) demonstrating that 15 min and 30 min are feasible timepoints for subsequent snRNA-seq experiments.

**Figure 1.**
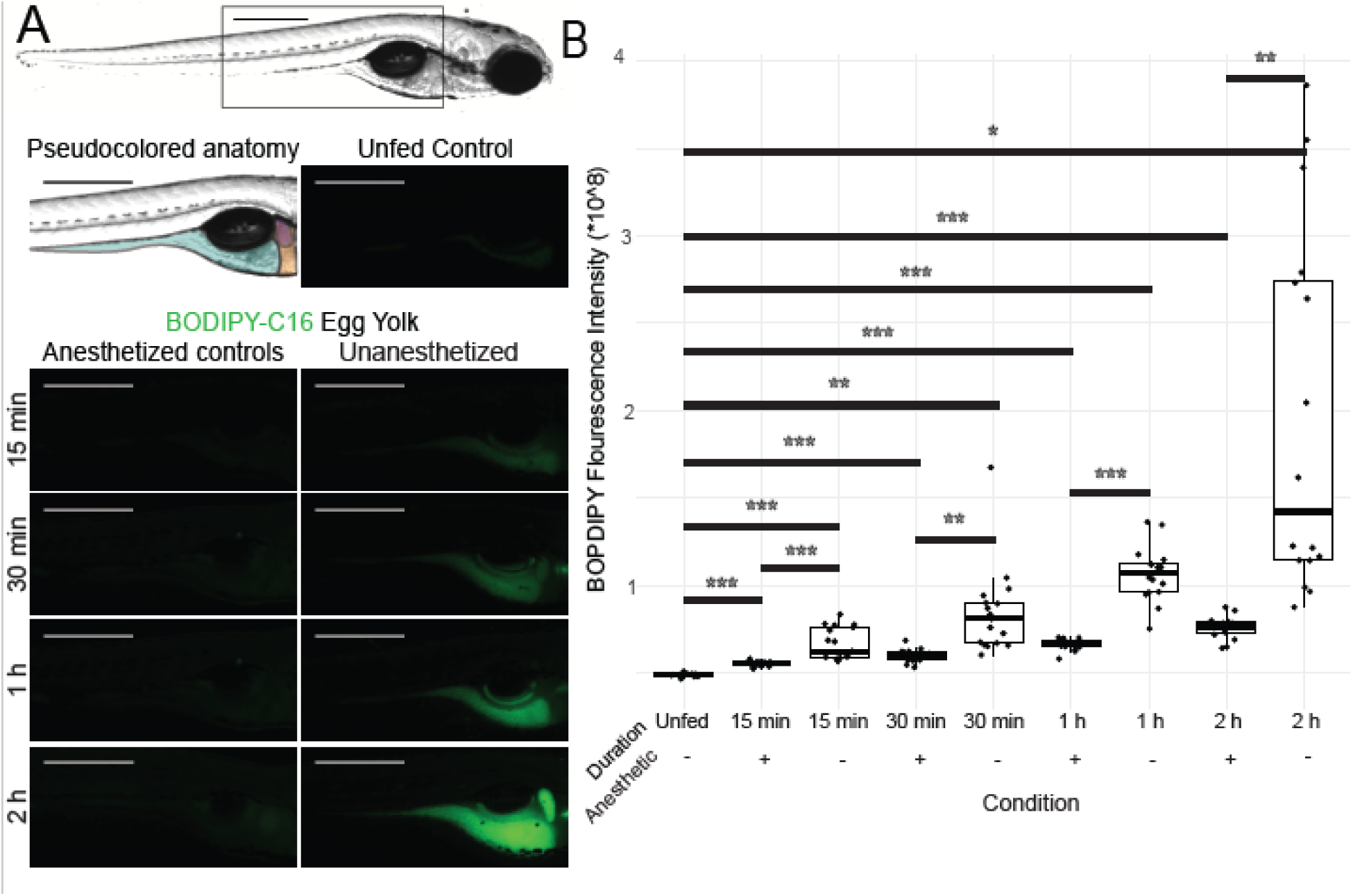
Fluorescent feeding assay to assess HLM consumption of larval zebrafish at acute feeding timepoints. A) Representative brightfield image of whole unfed 6 dpf larval zebrafish; cropped image region, with pseudocolored anatomy for visual reference: intestine (cyan), liver (orange), gallbladder (purple); and representative 50 ms exposure fluorescent images of the cropped gut region following BODIPY-C16 egg yolk meal after, 15 min, 30 min, 1 h, and 2 h feeds, and an unfed control (scale bar = 500µm). B) Background-normalized quantification of 20 ms fluorescence intensity. Welch two sample t-tests p-value ≤ 0.05*, 0.01**, 0.001*** with Bonferroni correction for multiple comparisons. N = 2, n = 10-15 larvae per timepoint.

### snRNA-seq sample collection, quality control and clustering

To maximize the ability to detect acute transcriptional changes, an snRNA-seq time course was completed utilizing timepoints established by the earlier fluorescent HLM feeding experiments, with the inclusion of a 4 h timepoint (comprised of 2 h of incubation in the feeding solution, followed by a 2 h chase in EM without EY) (Fig 2A). Immediately upon completion of each feeding timepoint, larvae were screened for lipid consumption, and nuclei were isolated using a protocol adapted from Martelotto (2020)^101^. In total, 15 samples were collected from unfed controls (n=3) and 5 high-fat feeding timepoints (15 min: n=3, 30 min; n=2, 1 h: n=3, 2 h: n=2, and 4 h (2 h + 2 h chase): n=2) (Sup Table 1). Overall, 202,945 nuclei were sequenced with 182,394 nuclei passing quality control filtering to result in medians of 1,279 UMIs per cell and 749 genes per cell (Sup Fig 1 B-D, Sup Table 1). 271 unique clusters were identified and displayed as a UMAP (Uniform Manifold Approximation and Projection; Fig 2B).

**Figure 2.**
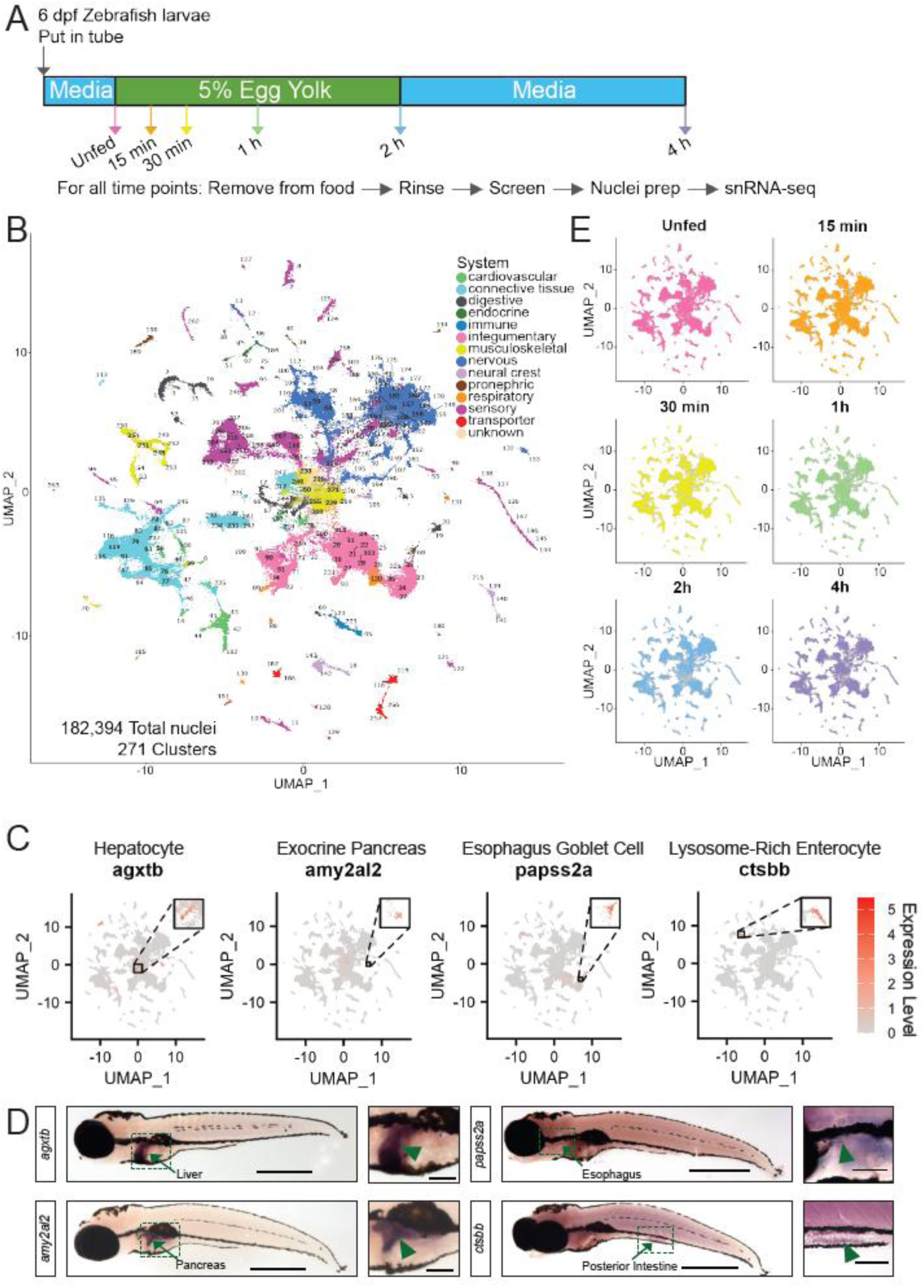
A whole-larva zebrafish atlas created using snRNA-sequencing sampled from a high-lipid feeding time course. A) A schematic summarizing the feeding timecourse used for sample collection for snRNA-seq. B) Integrated UMAP projection of 182,394 nuclei (15 total samples, each comprised of 15 pooled whole 6 dpf larvae) from 5 high-lipid feeding timepoints and an unfed control, integrated and clustered into 271 clusters and grouped by system. C,D) Feature plots (C) and *in situ* hybridization (D) highlighting marker gene specificity for *agxtb*: hepatocytes, *ctsbb*: lysosome-rich enterocytes, *amy2al2*: exocrine pancreas, *papss2a*: esophagus goblet cells. Dashed boxes represent area of detail zoom. Scale bars for whole larvae are 50 µm, scale bars for zoomed sections are 10 µm. N = 2, n = 10-16 larvae per sample. Sense probe images and additional genes in Supplemental Figure 2. Probe details are found in Supplemental Table 4. E) UMAP projections of the snRNA-seq atlas highlighted by timepoint (color) relative to the whole atlas (gray).

### Atlas clusters represent 167 distinct cell types

To be able to contextualize our results at the single-cell level, it was essential to identify the cell type represented by each cluster. To determine the relatedness of the clusters, hierarchical clustering (Seurat R package) was performed to produce a cluster tree based on transcriptional profile similarity (Sup Fig 1F). Using existing expression databases as references^80–82,84,85,87^, each cluster was assigned a cell type annotation. While 120 clusters were identified as discrete cell types, the remaining 151 clusters grouped into 47 cell types, indicating that some clusters are likely to represent subclasses within a cell type. To facilitate streamlined downstream analyses, the 167 cell types were further organized into 38 tissues and 14 system-level annotations, based on ZFIN^87^ ontology terms (Sup Table 2), and guided by cluster tree organization and known biological information.

Several digestive system clusters were validated using *in situ* hybridization of top marker genes (Fig. 2C, D, Sup Fig 2, Sup Table 4). For all but one of the genes assayed, the expression pattern matched the original annotation. The gene that did not match was CR848047.1 (Sup Fig 2H). Based on that and a reinvestigation of other marker genes, our original snRNA-seq cluster annotation was updated from “intestinal epithelial progenitor” to “*notch1*+ neural progenitors” to reflect the observed localization pattern of mRNA. Once clusters were identified by their corresponding cell types, it was then possible to describe the response of each cell type to the HLM.

### Feeding does not impact cluster composition

Developmental scRNA-seq time courses often describe shifts in cellular identities with time^80–82^. As feeding could theoretically stimulate differentiation of a new cell type, or expansion/contraction of existing cell populations, it was critical to determine if cluster composition differed between feeding timepoints. To test this, we utilized the Propeller^78^ function of the Speckle statistical package in R. We found no evidence of significant changes in clusters’ relative proportions (FDR > 0.05) between feeding timepoints (Sup Fig 1E,F). Additionally, each timepoint was plotted on the UMAP, which demonstrates that the UMAPs for each timepoint are strikingly similar (Fig. 2E). This supports the conclusion that cells maintain their identities and relative proportions, regardless of the experimental feeding timepoints within the tested postprandial timeframe.

### HLMs do not broadly impact cell proliferation

Previous intestinal scRNA-seq studies in mice and pythons have identified cell types that showed an increase in proliferation hours or days after a HLM^57,58^. To determine if any cell types in our data set show similar increases in proliferation, every nucleus was scored for its cell cycle stage based on expression of marker genes (Sup Fig 3A,B). Proportions of nuclei in each cell cycle phase are shown in Supplemental Figure 3D. 37 clusters showed changes to cell cycle phase proportions over the time course (Sup Fig 3C). Most of these (30/37) showed an increase in proliferative states (S and G2M) after feeding. The increase primarily occurred at the 2 h timepoint with a return to baseline by the 4 h timepoint, particularly in the oral/pharyngeal epithelium, pharyngeal periderm cell types, and the nervous and sensory systems. Despite these small transient increases in proliferation at 2 h, overall, the HLM did not exert major changes on proliferation.

### A HLM induces both cluster-specific and global transcriptional responses

Hundreds of genes are known to change following a HLM^35,57^. However, the full scope of transcriptional changes that occur throughout the body has not been described within a single study. To understand the transcriptional dynamics occurring in each cluster over the course of the HLM meal, a likelihood ratio test (LRT)^93^ was used to determine which genes, in which clusters, shifted in expression over the feeding time course. Most (236/271) clusters contained at least one LRT differentially expressed gene (DEG). Consistent with previous HLM feeding studies, established lipid responsive-genes (*plin2*, *apoa4a*, *apoa4b.2, apoa1a, apoea*)^35,37,38,42,57^ were found to be significantly upregulated in anterior enterocyte clusters (EnteroAnte short cell type name), supporting the overall validity of our data.

To test how transcription activity varied across clusters, DEGs and the clusters in which each was differentially expressed were considered in terms of DEG:cluster pairs. The 10,851 total DEG:cluster pairs were hierarchically clustered into one of 6 response patterns (Extended, 30 min, Chase, Downregulated, Long Feed, and Early) based on time course expression (Fig 3A). Most (251/271) cell type clusters have multiple DEGs, which frequently belong to different response patterns. 56 cell type clusters even have all 6 patterns represented, suggesting a diversity of transcriptional responses can occur within the same cell type. EnteroAnte-2,an intestinal enterocyte cluster with a known role in dietary lipid handling, is one such cluster. Genes from EnteroAnte-2 that exemplify each of the 6 patterns are shown in Fig 3B. The Early response pattern (n=2088; e.g. *nocta*) is comprised of genes that are upregulated specifically at 15 min, while the Extended response pattern (n=826; e.g. *flvcr1*) contains genes initially upregulated at 15 min that continue with elevated transcriptional levels through 1 h. There is also a 30 min response group for genes that were initially upregulated at that time (n=412; e.g. *slc26a6.1*). Downregulated genes (n=2106; e.g. *lpin2*) fall into a single response group, showing most downregulation occurs early at 15 min and is maintained over the time-course though some downregulation does not occur until 1 h. The Long Feed response group (initially upregulated at 1 h or 2 h of feeding; n=3516; e.g. *apoa4a*) contains the most DEG:cluster pairs. The final pattern consists of genes upregulated during the Chase period (n=1903; e.g. *nupr1b*).

**Figure 3.**
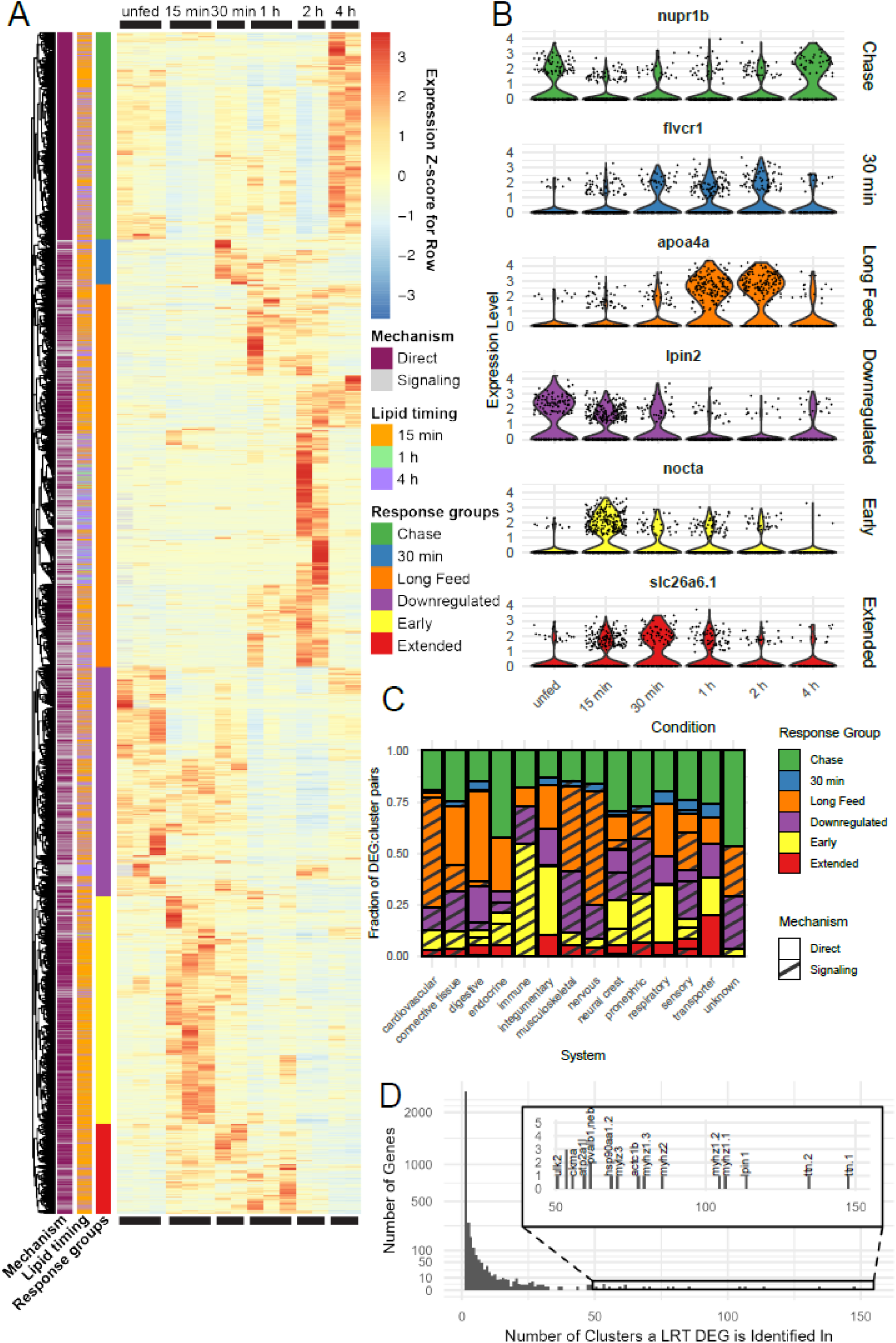
LRT differential expression of genes throughout high-lipid feeding time course. A) Heatmap showing normalized expression of all significant DEG:cluster pairs from LRT analysis. B) Violin plots showing expression of exemplary genes from the EnteroAnte-2 cluster for each response group, relative to time. C) Proportion of DEG:cluster pairs in each response group by system and putative mechanism of response. D) Histogram showing the number of clusters in which each DEG is identified by LRT analysis.

As we have shown, lipids are in the intestine within 15 min of feeding, but the bulk does not appear in the liver until 1-2 h^29^, and even more peripheral tissues, such as the pancreas, do not have noticeable lipid levels until 4 h^29^. Using these reference points, each cell type was scored for the timing of its likely accumulation of dietary lipid (15 min, 1 h, or 4 h). Numerous tissues have DEGs that respond prior to their lipid accumulation. For example, the hepatocytes have 20 genes (*si:dkey-85k7.7, hsd20b2, DAB2, pfkfb4b, prelid3b, bzw1b, chac1, gpcpd1, gch1, lpin1, nocta, foxo1a, ulk2, slc25a33, stk35, c7b, rpn2, errfi1a, pnpla2*) that are part of either the Early or Extended response groups, even though dietary lipid does not significantly accumulate in the liver until 1-2 h. Therefore, these hepatocytes may be receiving signals from other HLM-exposed cell types to initiate this response. Interestingly, many of these early genes have known roles in metabolism, suggesting metabolic remodeling in cells begins prior to nutrient arrival. The diversity of signaling pathways involved remains unknown, but we can initially map the transcriptional changes that occur before lipid accumulation at a cell type resolution organism-wide (Fig 3A; Signaling mechanism). On the other hand, many DEG:cluster pairs occur after lipid has arrived and thus may be due to Direct sensing of lipid (Fig 3A). One example in the hepatocytes is the low-density lipoprotein receptor, *ldlra,* which is part of the Chase response group and thus this upregulation occurs after lipid has accumulated in the liver.

Different clusters and the systems into which they are grouped, respond to the HLM with different distributions of response groups and mechanisms. Most have more late responses (e.g. Long Feed and Chase groups, Fig 3C) than early ones (e.g. Early and Extended groups), matching what is seen in the overall DEG:cluster pairs. However, the immune and integumentary systems both have more Early responses than any other response group (Fig 3C). While these responses fall within the same response group, they are likely controlled by different mechanisms. At 15 min when the Early responses occur, the immune cells are spread throughout the organism^102^ and thus, most have likely not yet been directly exposed to ingested lipids, so the responses fall under the Signaling mechanism. On the other hand, the integumentary system responses are all in the Direct group, as these clusters are all exposed to lipid in the environment at the beginning of the meal, either against the skin or in the most anterior regions of the alimentary canal.

These data raise the question of whether the diverse cell types are responding to the HLM in the same manner. Most DEGs were present in one or only a few clusters (Fig 3D), suggesting cell type specific HLM responses. Within the small subset of DEGs that respond across many clusters, most (11/18 DEGs in ≥ 50 clusters) are cytoskeleton related, suggesting that there may be an overarching cytoskeletal rearrangement occurring, primarily as part of the Chase response group.

To determine what types of genes and pathways were responding to the HLM, both Kyoto Encyclopedia of Genes and Genomes (KEGG) pathway and Gene Ontology (GO) terms analyses were conducted. Most of the enriched KEGG pathways were related to metabolism or signaling (Fig 4A) and appear across response groups and in both the Direct and Signaling response mechanisms (e.g. Protein processing in endoplasmic reticulum, FoxO signaling, Cytoskeleton in muscle cells). Interestingly, one of the canonical lipid response pathways (PPAR signaling) is restricted to the Direct group, consistent with its known role as a key nuclear hormone receptor modulated by lipids^103^. Also, mTOR signaling is only significant in the Direct group connecting lipid accumulation with cellular energy state changes. Interestingly, mTOR is also implicated in controlling genes varying in many clusters as it contributes to regulation of the cytoskeleton as well as two of the other genes identified as LRT DEGs in many clusters (*lpin1* and *ulk2*). The GO term analysis shows similar patterns of many terms shared between response groups and mechanisms (e.g. protein folding chaperone, structural constituent of ribosome, microfilament motor activity; Fig 4B). The GO terms also identify notable Direct group restricted terms such as lipid transporter activity, endopeptidase activity, nuclear receptor activity, and kinase regulator activity. These terms suggest that specific roles in metabolism are regulated by lipid accumulation. The GO analysis also identifies several terms restricted to the Signaling group (e.g. amino acid transmembrane transporter activity, histone H3K4 methyltransferase activity, cell adhesion molecule binding, glutamate-gated receptor activity), suggesting that some pathways are specifically regulated prior to lipid accumulation.

**Figure 4:**
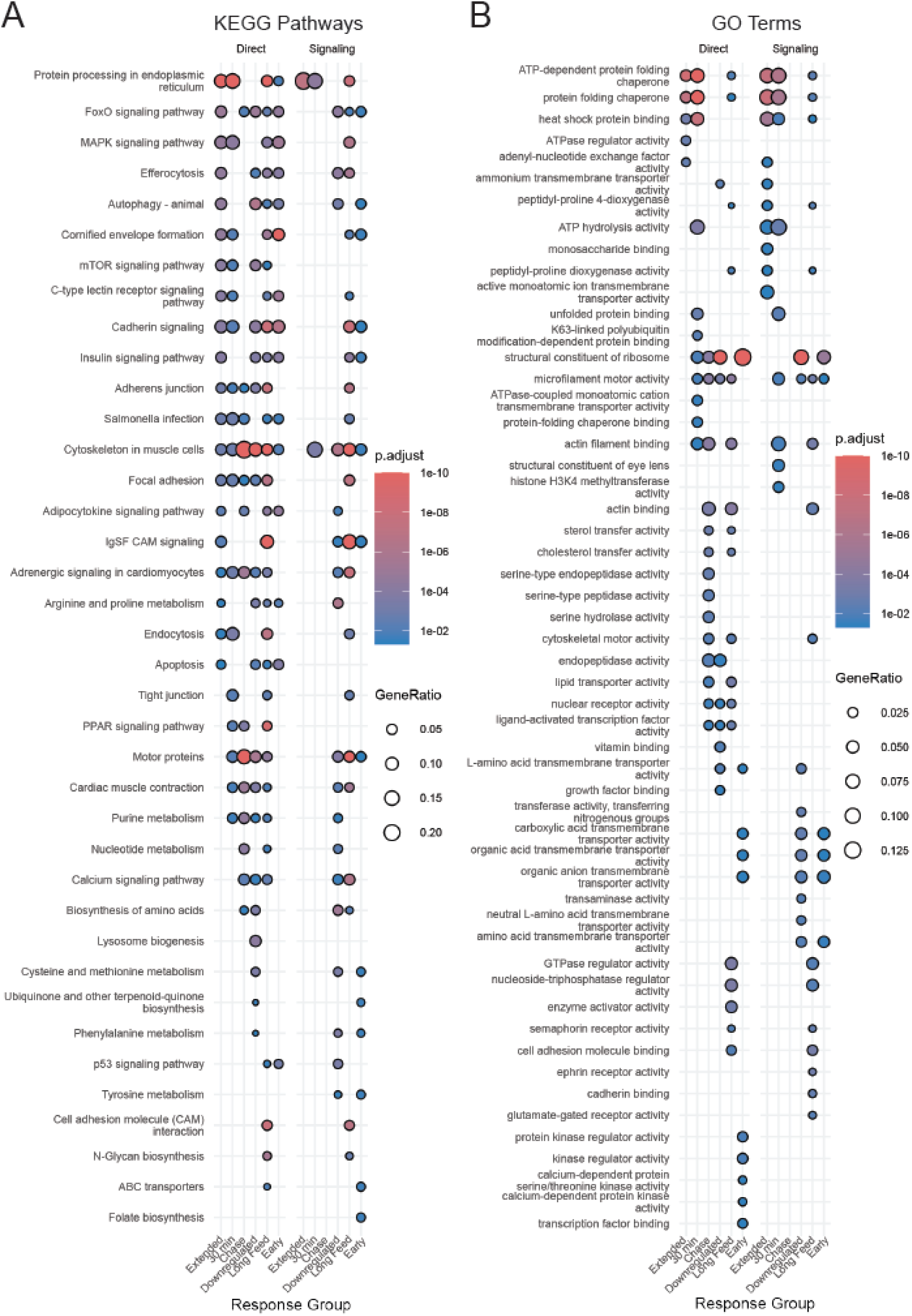
Pathway analysis of LRT DEGs reveals pathways restricted to direct lipid response. Compilation of the top 10 enriched KEGG pathways (A) and GO terms (B) per LRT response group split by possible direct or signaling mechanism category. P-adjusted color scale is cut so that any p-adjusted value less than 10^-10^ is shown as 10^-10^. Gene ratio is the fraction of genes identified from a KEGG Pathway or GO term out of the total number of genes in the database associated with that KEGG Pathway or GO term.

### Pairwise differential expression (DE) tests identify similar response patterns to LRT analysis

To verify that the LRT DE faithfully represents the HLM feeding response, pairwise DE analyses were also performed between each fed timepoint and the unfed control. Expression patterns of the pairwise DEG:cluster pairs show similar types of responses (Early, Long Feed, Chase, etc.) as the LRT analysis (Sup Fig 4A). Pairwise data also indicate that most DEGs occur at the 1 h and 2 h timepoints (Sup Fig 4B) echoing the finding that most DEGs were part of the Long Feed response group (Fig 3A). Additionally, pairwise analysis shows that most DEGs exhibit significant expression changes at only a single timepoint (Sup Fig 4B), with the greatest overlap being between 1 h and 2 h feeds. Furthermore, this pairwise analysis corroborates that early responding clusters are enriched in the integumentary system (Sup Fig 4D) while additionally revealing early responsiveness in the cardiovascular system.

The LRT and pairwise DE analyses were compared at the DEG:cluster pair level, revealing around a 40% concordance between the two methods (Sup Fig 4C). The LRT and pairwise comparisons each identified ∼10,000 DEG:cluster pairs. 4,113 DEG:cluster pairs were shared between the two analyses, meaning that more than half of the DEG:cluster pairs in each analysis were unique to that method (62% and 58% for LRT and pairwise respectively) and combined they create a rich and complex picture of the HLM response.

### Identifying HLM-specific versus general feeding responses

While it was assumed that many of the transcriptional differences described above were driven by lipids in the HLM, the time course does not distinguish this from a response to other components in the meal or simply a general response to feeding. To interrogate the HLM-specific response, we queried an existing zebrafish feeding study from our lab^35^ that performed bulk RNA-seq to compare high- and low-lipid feedings in larval zebrafish gastrointestinal tissue (dissected intestine, liver, and pancreas). At 1 h, numerous genes were identified that were differentially regulated by both a HLM (egg yolk) and low-lipid meal (egg white; LLM); however, this overlap was reduced at the 4 h timepoint suggesting the response to a particular meal may diverge over time (Fig 5A, B). Importantly, we identified many lipid-associated genes (e.g. *plin2, g0s2*, *cpt1b, elovl5, hadhb*, and several apolipoprotein genes) as specific to the HLM at both 1 h and 4 h (Fig 5C, D). These upregulated genes were enriched in GO terms and KEGG pathways related to lipid processing (Fig 5D). In contrast, the specific response to low lipid LLM meal included many genes involved in antiviral immunity (e.g., *ifnphi4, rsad2, isg15, ifit8, ifit14, ifit15, ifi28.1*; Fig 3A,B).

**Figure 5:**
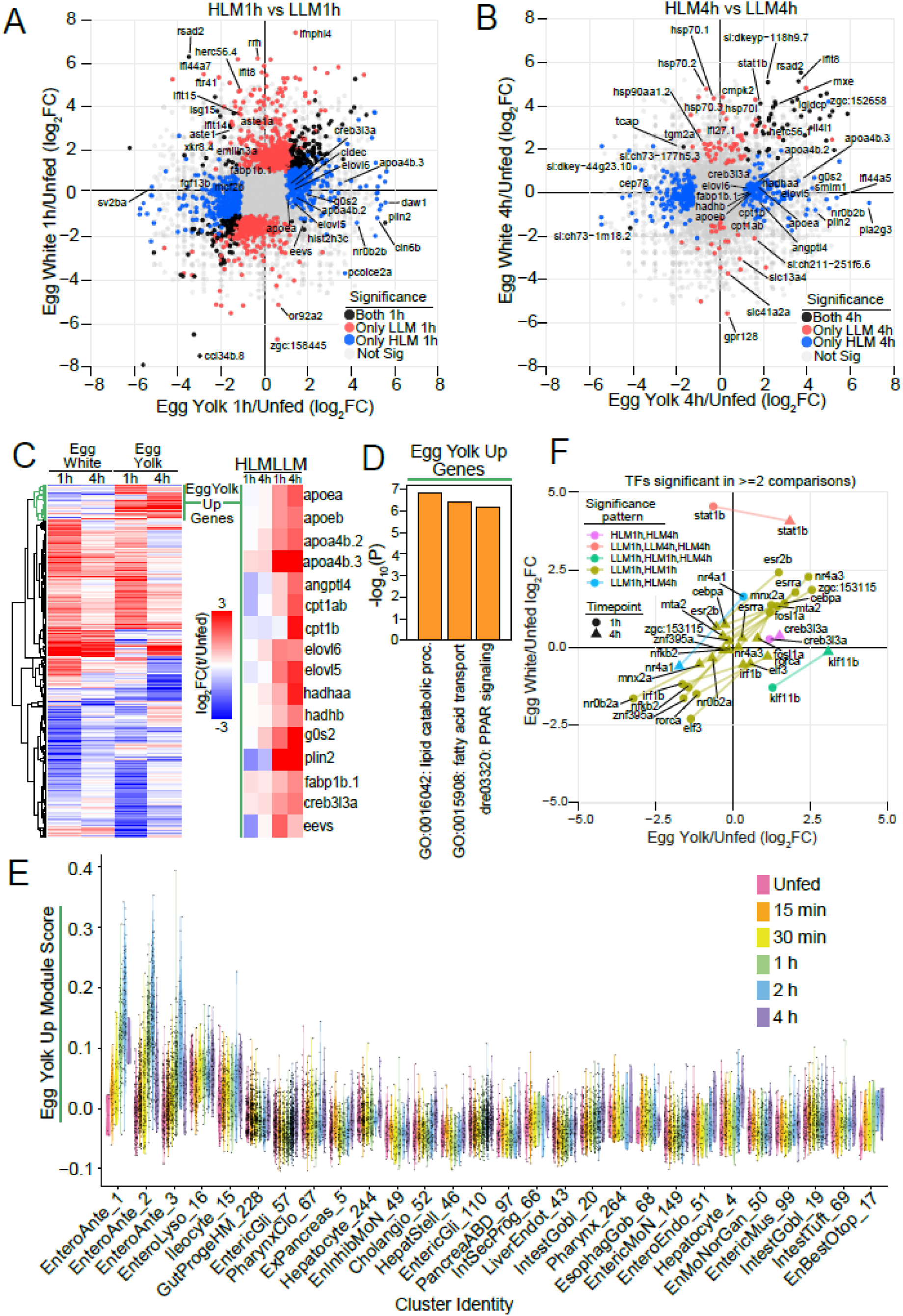
Feeding elicits general and nutrient specific responses. A,B) Scatterplots showing the log2 fold change values for comparisons of fed (egg white (LLM) or egg yolk (HLM)) to unfed for genes from the Zeituni *et al.* 2016^35^ study at 1 h (A) and 4 h (B). C) Clustered heatmap showing log2 fold change values for all 4 comparisons for genes significantly differential in at least one comparison (p-adj ≤0.05, abs(log2 fold change) ≥ 1). Heatmap of log2 fold change values for example lipid-related upregulated HLM-specific genes (right). D) Top pathway and ontology terms for the upregulated HLM-specific genes. E) Module score for the combined list of HLM-specific genes in the snRNA-seq atlas for each cluster and feeding condition. F) Scatter plot of log2 fold change values for TF found to be significantly differentially expressed in at least 2 comparisons in the bulk data.

To translate the HLM-specific upregulated response from the bulk RNA-seq on dissected guts (intestine, pancreas, liver) to the snRNA-seq time course, we selected 28 clusters from the snRNA-seq HLM atlas that would be represented in dissected zebrafish larvae digestive tracts. We found that not only are the HLM-up genes most highly expressed in the EnteroAnte clusters, but their average expression is substantially upregulated following HLM in these cells (Fig 5E). This highlights the HLM-specific response that occurs in anterior enterocytes where lipid is absorbed from the intestinal lumen and packaged into chylomicrons for transport around the body^25^.

Additionally, there are 242 unique upregulated pairwise snRNA-seq DEGs in the 28 digestive tract clusters. Of those, 15 are matched to EY specific responses (*zgc:85843, apoa4b.2, apoa4b.3, fabp1b.1, apoea, plin2, cyp3c3, apoeb, me1, sptbn5, elovl5, creb3l3a, atf3, g0s2, ccser2b*) and 22 are matched to responses shared between HLM and LLM (*bbox1, abhd3, abca1b, lmbr1l, cebpa, prelid3b, slc25a25a, creld2, hsp70.2, dnaja1, flvcr1, sult1st1, si:dkey-22f5.9, hspa4a, hyou1, pdia4, ugt5a2, afp4, hsp90aa1.2, bzw1b*). As both the HLM-specific and the HLM/LLM shared bulk DEG sets are ∼200 genes, approximately 10% of both sets are captured. However, many previously undescribed responses are also captured that may be specific to individual cell types. Interestingly, and in line with the previously noted importance of the EnteroAnte clusters as part of the feeding response, 34 of the above 37 DEGs are DEGs in the EnteroAnte clusters in the snRNA-seq data.

To identify transcription factors (TFs) that might oversee the lipid-specific response network, TFs were identified that were upregulated only in HLM at both 1 h and 4 h, and it was found that only *creb3l3a* was upregulated in both HLM feed lengths, but neither LLM feed lengths (Fig 5F), placing it as a likely regulator of the HLM specific response.

### Prioritizing putative targets of Creb3l3 using snRNA-seq data

Creb3l3 has previously been correlated with the digestive organ dietary lipid transcriptional response^56,65–67,69,104–106^, so identifying it as being important in the HLM-specific response here was not unexpected. However, the specific digestive cell types for which Creb3l3 is important have not been comprehensively characterized. The zebrafish encodes two paralogs of *creb3l3*: the previously mentioned *creb3l3a* and an additional paralog, *creb3l3b*. Our data shows that both *creb3l3* paralogs are highly expressed in 3 clusters (EnteroAnte-1, EnteroAnte-2, EnteroAnte-3) with *creb3l3b* also highly expressed in 5 additional clusters (Hepatocyte-4, CardiacMus-185, Colangio-52, EnBestOtop-17, Ileocyte-15; Fig 6A). We previously found no phenotype in zebrafish mutant for single *creb3l3* gene, but demonstrated that double mutants exhibit impaired digestive organ lipid handling^56^. This study also completed bulk RNA-seq in 4 states: whole *creb3l3* double mutant (*creb3l3*(-/-)) zebrafish larvae compared to double heterozygous siblings (*creb3l3*(+/-)) in unfed control and HLM fed conditions. Reanalysis of this data found that 88 genes are differentially expressed when comparing the creb3l3(-/-) samples to the *creb3l3*(+/-) samples while taking feeding status into account (Fig 6B). Hierarchical clustering of this bulk data’s expression across the 4 conditions revealed these 88 genes have 6 main patterns: 1) “Upregulated, HLM downregulated” genes are upregulated in the absence of functional Creb3l3 but downregulated in following the HLM. 2) “Upregulated, not HLM responsive” genes are also upregulated in the *creb3l3(-/-)* zebrafish but they do not appear to respond to the HLM. 3) “Upregulated, HLM induced” is the final group of genes upregulated in the absence of Creb3l3. 4) “Downregulated uniformly” represents genes that are downregulated in the absence of Creb3l3 for both the unfed and HLM conditions. 5) “Blunted, HLM induction” are genes that are induced by the HLM but have a lower degree of induction without Creb3l3. 6) “Eliminated HLM induction” is very similar to the previous class but they show complete or near complete elimination of HLM induction in the *creb3l3(-/-)* fish (Fig 6B). Interestingly, these 88 *creb3l3*(-/-)-affected genes include 10 (*apoea, apoa4b.2, apoa4b.3, angptl4, cpt1ab, cabp5a, per2, fabp6, klf11b, atf3*) of the 192 HLM-up genes from the Zeituni *et al*. 2016 dataset, which is greater overlap than would be expected by random chance (Fisher’s Exact Text, p = 1.349*10^-10^). Accordingly, *apoea, apoa4b.2, apoa4b.3,* and *klf11b* are all found in the “Eliminated HLM induction” group, while the other genes are scattered among all 5 other groups. Some of the genes that show reduced HLM induction in *creb3l3(*-/-) are highly expressed in the enterocyte (EnteroAnte) clusters where *creb3l3a* and *creb3l3b* are also highly expressed (Fig 6A,B, Supp Fig 5). These co-expressed genes are also more likely to be LRT DEGs than the other *creb3l3*(-/-)-affected genes (Fisher’s Exact test, p = 0.0004998; Fig 6D). In fact, 3 (*apoa4b.2, apoa4b.3, apoea*) of the 10 *creb3l3*(-/-)-impacted genes that are also EY-up are found to be both expressed in the EnteroAnte clusters, and are LRT DEGs in those clusters making them particularly interesting as putative Creb3l3 targets (Fig 6C). This implicates Creb3l3 in regulating an important portion of the EY feeding response specifically in the enterocytes that serve as the primary location of dietary lipid uptake.

**Figure 6:**
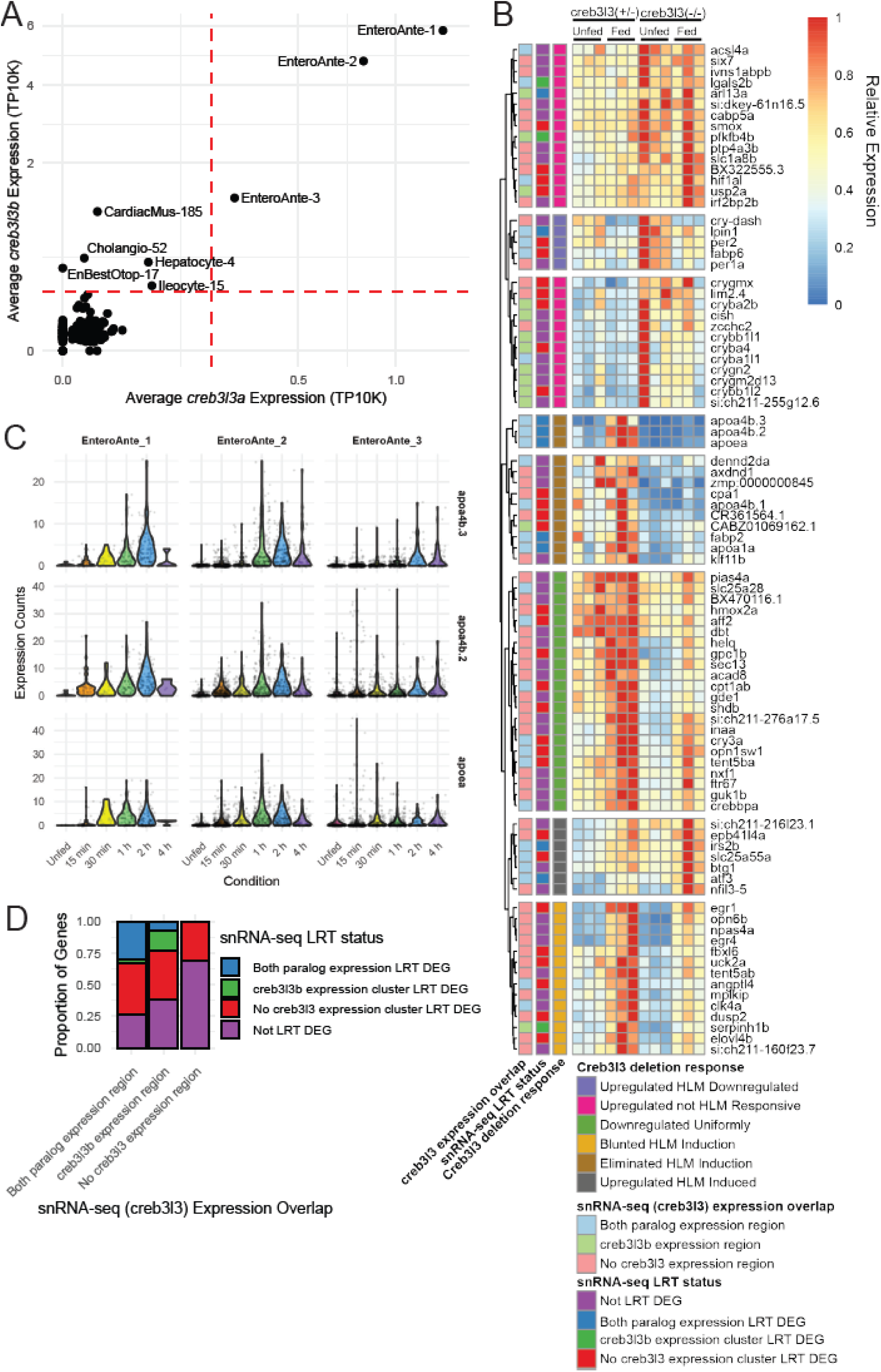
Enterocytes are critical for Creb3l3 mediated responses to a HLM. A) Average expression of *creb3l3a* and *creb3l3b* in every cluster in the snRNA-seq atlas. Red lines denote TP10K of 0.2, our cutoff for determining if the paralog is expressed in the cluster. B) Normalized expression of each *creb3l3(-/-)* impacted gene from the Sweeney *et al.* 2025 bulk RNA-seq data in those samples annotated by the type of response in *creb3l3(-/-)* fish, where the gene is expressed in our snRNA-seq and if the gene is a LRT DEG in our snRNA-seq. C) Violin plots of snRNA-seq expression of *apoa4b.2, apoa4b.3,* and *apoea* in the EnteroAnte clusters by condition. D) Proportion of Creb3l3 responsive genes that are LRT DEGs in each expression category.

These data support the conclusion that zebrafish have a robust transcriptional response to a HLM. This response is initiated within 15 min of feeding and progresses through the longest timepoint assayed (4 h). The response contains both general feeding components, as well as nutrient-specific components, some of which are modulated by the transcription factor Creb3l3.

## DISCUSSION

The transcriptional response to a HLM is a complex, multistage process spread across the entire organism. While other studies have provided invaluable information about this response^35,57^, they have lacked high spatial and temporal resolution. This snRNA-seq atlas captures the transcriptional responses to this stimulus with high temporal and cell type resolution. Some components of the response may be controlled by direct lipid sensing of local extracellular or intracellular lipids, while other cellular HLM responses are likely regulated by signaling from other cells or long-range signals (e.g. hormones, synaptic transmissions). In the earliest timepoint, robust transcriptional responses were observed in cells that likely responded to each of these methods, exemplified by the integumentary system (direct sensing) and the immune system (signaling).

Most of the integumentary system response at the 15 min timepoint is in the oral/pharyngeal epithelium and pharyngeal periderm cell types. The oral region, specifically regarding lingual lipase released by von Ebner’s glands, has been previously categorized as important for dietary lipid preference^107^. That cell types in this region are responsive to the meal may implicate them as playing a role in signaling to the rest of the body about the nutrients in food and helping to prepare the organism for the meal.

The immune system was also enriched for 15 min responses, but those cell types are not likely to have accumulated dietary lipid at that time. Thus, they may be receiving signals from cell types or microbes that are exposed to the HLM. High fat diets have long been known to impair immune function^108–111^, and more recent work has highlighted the role of the intestinal microbiome in this process^112,113^. As such, it was predictable that the HLM has an impact on immune cell transcription, but the observation that these transcriptional responses occur after only 15 min was unexpected.

The long-feed response observed in the 1 h and 2 h groups results includes many more DEGs than at earlier timepoints. In fact, it contains many of the canonical HLM response genes identified in prior studies (*mttp*, *plin2*, *apoa4*, etc.)^35,38,57^. Additionally, many of the lipid-specific responses (Fig 5) identified by this atlas occur at these timepoints within the EnteroAnte clusters. These cells are known to absorb dietary lipid and package the lipids into lipoproteins for export to the rest of the body. Many of these enterocyte genes are targets of the Creb3l3 transcription factor, which was identified previously as a regulator of lipid-specific responses^56,66,104^. Our analysis independently identified Creb3l3 as a regulator of these lipid-specific responses. We also find that many Creb3l3 responsive genes are differentially regulated in our snRNA-seq data, though only a subset of them are highly expressed in *creb3l3* expressing tissues. This provides compelling evidence that Creb3l3 is mediating the lipid-specific response, though we still do not understand the ultimate functions of Creb3l3 targets.

The chase response aligns with lipid accumulation throughout the entire organism. Multiple cytoskeletal genes are upregulated in many clusters at this timepoint. This implicates cytoskeletal remodeling in the whole-animal as a coordinated lipid response across many tissues. Intriguingly, we have previously documented HLM-induced nuclear ruffling in enterocytes^35^. Perhaps this ruffling phenomenon is related to the cytoskeletal remodeling triggered by these transcriptional changes, and it may occur in other cell types as well. While the mechanism behind these widespread cytoskeletal gene expression changes is yet to be determined, it could be related to mTOR signaling. The role of mTOR in regulating the cytoskeleton is well characterized^114–117^. Our KEGG pathway analysis demonstrates that mTOR signaling is active, specifically in cells that have likely been exposed to dietary lipid (Fig 4A) and therefore could mediate these cytoskeletal changes.

Interestingly, two of the other genes that are differentially expressed in many clusters (*lpin1* and *ulk2*) are known to be influenced by mTOR^118,119^. They are both found in the downregulated response group, concurrent with their position as being inactivated by mTOR^118,119^ and tend to be downregulated at later timepoints, making them possible direct lipid responders. Lpin1 inhibits SREBP, a master regulator of lipid metabolism, so its downregulation is consistent with the upregulation of SREBP that is known to occur after a HLM^119,120^. Ulk2, however, is a regulator of autophagy^118,121–124^ and has known roles in regulating glucose and lipid metabolism^125,126^. The widespread downregulation of this gene is consistent with nutrient utilization changes across the organism in response to the meal.

While the LRT and pairwise DE methodologies showed remarkable similarity, they did only share ∼40% of cluster gene pairs with each other. This discrepancy could be explained by the fact that the two analyses test different statistical hypotheses. For example, the LRT detects any gene with significant variance across the entire time course, allowing it to identify genes that change between the fed timepoints even if an individual timepoint is not necessarily different from the unfed condition. Nonetheless, one may still be able to identify subtle dynamics that are revealed by either DEG analysis and uncover additional biology related to specific genes, clusters, and timepoints.

One limitation of this study is that while this extensive snRNA-seq time course is provided for the HLM, the ability to distinguish between genes induced by eating and those specifically induced by a HLM is derived from a comparison to a low-lipid meal gastrointestinal bulk RNA-seq experiment. This limits the ability to understand, outside of digestive tissues, what responses are lipid specific as opposed to general feeding responses. Evaluating this would require whole-animal snRNA-seq data from a low-lipid feeding. Additionally, the egg yolk HLM is a complex meal, as is the egg white LLM. The HLM meal, while something found in a human diet, contains many different lipids and proteins, so the specific transcriptional responses cannot be attributed to a specific nutrient type. The LLM is similarly complex, and the differences in feeding response for the two could be due to any number of nutrient changes. Therefore, while the specific nutrients causing the transcriptional differences cannot be identified from these data, future studies can explore the impact of specific meal components.

Overall, this whole-vertebrate snRNA-seq atlas resolves the transcriptional dynamics of a HLM and distinguishes between direct and signaling-controlled meal responses. These findings allow us to better understand what genes and cell types are critical at various stages of response to a HLM. Future studies will dive deeper into the components of the anterior enterocyte response, gut-brain axis signaling as a part of the HLM response, and the role of transcription factors, such as Creb3l3, in regulating these responses. These studies will enable us to decipher the elements of a normal HLM response and better understand how these elements may be perturbed in disease states.

## RESOURCE AVAILABILITY

### Materials availability

All unique/stable reagents generated in this study are available from the corresponding author Steven A. Farber.

### Data and code availability

- snRNA-seq data generated by this work is available from GEO at GSE346015.
- All original code is available on GitHub at cbrow222/Brown_Biederman_et_al_2026_code_and_figures.
- The bulk RNA-seq data from Zeituni *et al.* 2016 that was reanalyzed can be found on GEO at GSE87704.
- The bulk RNA-seq data from Sweeney *et al.* 2025 that was reanalyzed can be found in the supplemental files for that paper.

## ACKNOWLEDGEMENTS

We gratefully acknowledge Alison Pinder for sequencing preparation; Frederick Tan, Xiaobin Zheng and Javier Carpinteyro Ponce for computational assistance and advice.

Funding for this project was provided by NIH R01DK093399 to J.F.R. and S.A.F., NIH F31DK127852 to M.B. and the Carnegie Institution of Science endowment to S.A.F.

## AUTHOR CONTRIBUTIONS

Conceptualization: M.B. and S.A.F.; Conducting experiments: M.B., C.E.B. and M.H.W.; Analyzing data: M.B., C.E.B., and C.R.L.; Figure creation: M.B., C.E.B., and C.R.L; Writing – original draft: M.B. and C.E.B.; Writing – review & editing: M.B., C.E.B., C.R.L., M.H.W., J.F.R. and S.A.F.; Funding acquisition: M.B., J.F.R. and S.A.F.; Supervision: J.F.R. and S.A.F.

## SUPPLEMENTAL INFORMATION

File 1: Supplemental figures and small tables

File 2: Supplemental Table 2

File 3: Supplemental Table 4

File 4: LRT DE results

File 5: Pairwise DE results

