## Supplemental Figures 1-5 and Tables 1 and 3 for "A time-resolved single-nucleus analysis of the whole-organism transcriptional response to a high-lipid meal"

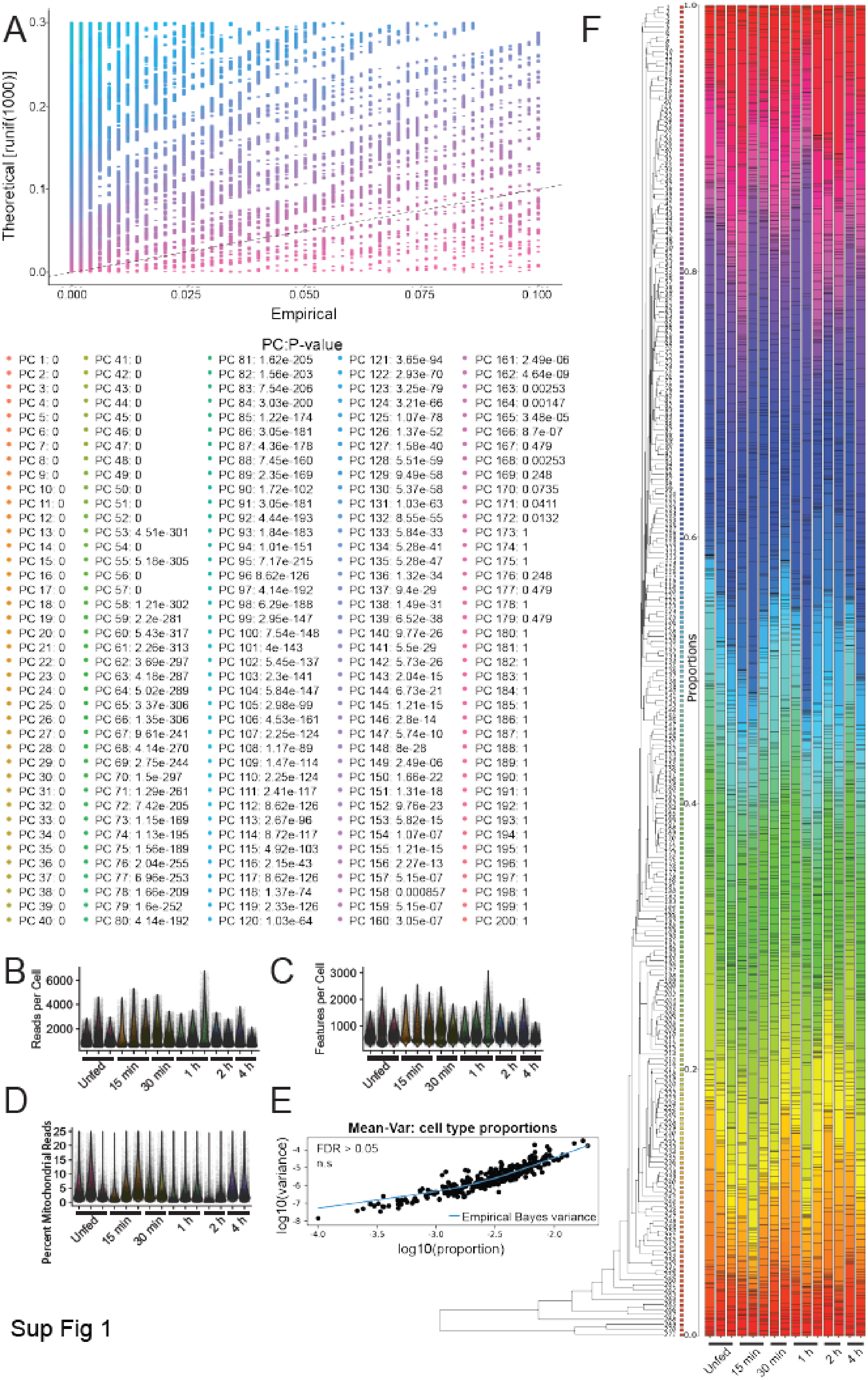

A
Theoretical [runif(1000)]
0.3
0.2
0.1
0.0
0.000
0.025
0.050
0.075
0.100
Empirical
PC:P-value
PC 1: 0
PC 2: 0
PC 3: 0
PC 4: 0
PC 5: 0
PC 6: 0
PC 7: 0
PC 8: 0
PC 9: 0
PC 10: 0
PC 11: 0
PC 12: 0
PC 13: 0
PC 14: 0
PC 15: 0
PC 16: 0
PC 17: 0
PC 18: 0
PC 19: 0
PC 20: 0
PC 21: 0
PC 22: 0
PC 23: 0
PC 24: 0
PC 25: 0
PC 26: 0
PC 27: 0
PC 28: 0
PC 29: 0
PC 30: 0
PC 31: 0
PC 32: 0
PC 33: 0
PC 34: 0
PC 35: 0
PC 36: 0
PC 37: 0
PC 38: 0
PC 39: 0
PC 40: 0
PC 41: 0
PC 42: 0
PC 43: 0
PC 44: 0
PC 45: 0
PC 46: 0
PC 47: 0
PC 48: 0
PC 49: 0
PC 50: 0
PC 51: 0
PC 52: 0
PC 53: 4.51e-301
PC 54: 0
PC 55: 5.18e-305
PC 56: 0
PC 57: 0
PC 58: 1.21e-302
PC 59: 2.2e-281
PC 60: 5.43e-317
PC 61: 2.26e-313
PC 62: 3.69e-297
PC 63: 4.18e-287
PC 64: 5.02e-289
PC 65: 3.37e-306
PC 66: 1.35e-306
PC 67: 9.61e-241
PC 68: 4.14e-270
PC 69: 2.75e-244
PC 70: 1.5e-297
PC 71: 1.29e-261
PC 72: 7.42e-205
PC 73: 1.15e-169
PC 74: 1.13e-195
PC 75: 1.56e-189
PC 76: 2.04e-255
PC 77: 6.96e-253
PC 78: 1.66e-209
PC 79: 1.6e-252
PC 80: 4.14e-192
PC 81: 1.62e-205
PC 82: 1.56e-203
PC 83: 7.54e-206
PC 84: 3.03e-200
PC 85: 1.22e-174
PC 86: 3.05e-181
PC 87: 4.36e-178
PC 88: 7.45e-160
PC 89: 2.35e-169
PC 90: 1.72e-102
PC 91: 3.05e-181
PC 92: 4.44e-193
PC 93: 1.84e-183
PC 94: 1.01e-151
PC 95: 7.17e-215
PC 96 8.62e-126
PC 97: 4.14e-192
PC 98: 6.29e-188
PC 99: 2.95e-147
PC 100: 7.54e-148
PC 101: 4e-143
PC 102: 5.45e-137
PC 103: 2.3e-141
PC 104: 5.84e-147
PC 105: 2.98e-99
PC 106: 4.53e-161
PC 107: 2.25e-124
PC 108: 1.17e-89
PC 109: 1.47e-114
PC 110: 2.25e-124
PC 111: 2.41e-117
PC 112: 8.62e-126
PC 113: 2.67e-96
PC 114: 8.72e-117
PC 115: 4.92e-103
PC 116: 2.15e-43
PC 117: 8.62e-126
PC 118: 1.37e-74
PC 119: 2.33e-126
PC 120: 1.03e-64
PC 121: 3.65e-94
PC 122: 2.93e-70
PC 123: 3.25e-79
PC 124: 3.21e-66
PC 125: 1.07e-78
PC 126: 1.37e-52
PC 127: 1.58e-40
PC 128: 5.51e-59
PC 129: 9.49e-58
PC 130: 5.37e-58
PC 131: 1.03e-63
PC 132: 8.55e-55
PC 133: 5.84e-33
PC 134: 5.28e-41
PC 135: 5.28e-47
PC 136: 1.32e-34
PC 137: 9.4e-29
PC 138: 1.49e-31
PC 139: 6.52e-38
PC 140: 9.77e-26
PC 141: 5.5e-29
PC 142: 5.73e-26
PC 143: 2.04e-15
PC 144: 6.73e-21
PC 145: 1.21e-15
PC 146: 2.8e-14
PC 147: 5.74e-10
PC 148: 8e-28
PC 149: 2.49e-06
PC 150: 1.66e-22
PC 151: 1.31e-18
PC 152: 9.76e-23
PC 153: 5.82e-15
PC 154: 1.07e-07
PC 155: 1.21e-15
PC 156: 2.27e-13
PC 157: 5.15e-07
PC 158: 0.000857
PC 159: 5.15e-07
PC 160: 3.05e-07
PC 161: 2.49e-06
PC 162: 4.64e-09
PC 163: 0.00253
PC 164: 0.00147
PC 165: 3.48e-05
PC 166: 8.7e-07
PC 167: 0.479
PC 168: 0.00253
PC 169: 0.248
PC 170: 0.0735
PC 171: 0.0411
PC 172: 0.0132
PC 173: 1
PC 174: 1
PC 175: 1
PC 176: 0.248
PC 177: 0.479
PC 178: 1
PC 179: 0.479
PC 180: 1
PC 181: 1
PC 182: 1
PC 183: 1
PC 184: 1
PC 185: 1
PC 186: 1
PC 187: 1
PC 188: 1
PC 189: 1
PC 190: 1
PC 191: 1
PC 192: 1
PC 193: 1
PC 194: 1
PC 195: 1
PC 196: 1
PC 197: 1
PC 198: 1
PC 199: 1
PC 200: 1
B
Reads per Cell
6000
4000
2000
Unfed
15 min
30 min
1 h
2 h
4 h
C
Features per Cell
3000
2000
1000
Unfed
15 min
30 min
1 h
2 h
4 h
D
Percent Mitochondrial Reads
25
20
15
10
5
0
Unfed
15 min
30 min
1 h
2 h
4 h
E
Mean-Var: cell type proportions
FDR > 0.05
n.s
log10(variance)
-4
-5
-6
-7
-8
Empirical Bayes variance
-4.0
-3.5
-3.0
-2.5
-2.0
log10(proportion)
F
Proportions
1.0
0.8
0.6
0.4
0.2
0.0
Unfed
15 min
30 min
1 h
2 h
4 h


Sup Fig 1

### Supplemental Figure 1: Atlas quality control checks

A) Jackstraw Plot used to determine the number of significant principal components. B-D) Violin plots of quality control metrics: Reads per cell (B), Features per cell (C) and Percent of reads that are mitochondrial (D). E) Logit transformation of $\log_{10}$ variance vs. $\log_{10}$ mean cluster proportion fitted to Empirical Bayes variance model (blue). True values (black) show no significant deviations from the model ($FDR > 0.05$) by an arcsin test with the Benjamini-Hochberg adjustment for multiple comparisons. F) Proportional distribution of clusters by sample with the clusters ordered and numbered by the hierarchical clustering shown.

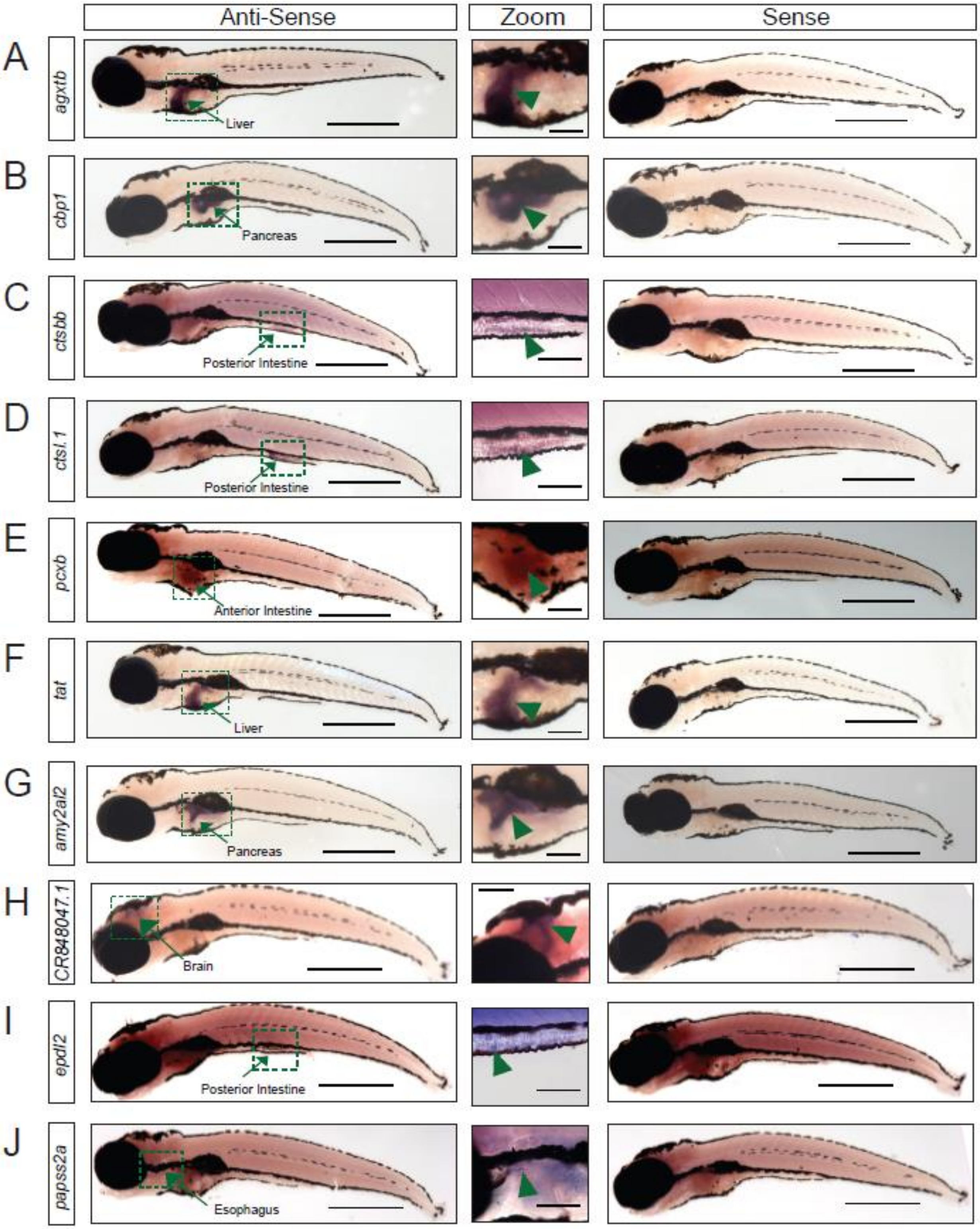


**Supplemental Figure 2. In situ hybridization of marker genes for digestive tissues of interest identified by snRNA-seq**

*In situ* hybridization of cluster annotation validation genes. A) *agxtb*: hepatocytes, B) *cpb1*: exocrine pancreas, C) *ctsbb*: lysosome-rich enterocytes, D) *ctsl.1*: lysosome-rich enterocytes, E) *pcxb*: anterior enterocytes, F) *tat*: hepatocytes, G) *amy2al2*: exocrine pancreas, H) *CR848047.1*: notch1+ neural progenitors, I) *epdl2*: ileocytes, J) *papss2a*: esophagus goblet cells. Dashed boxes represent area of detail zoom. Scale bars for whole larvae are 50 µm, scale bars for zoomed sections are 10 µm. N = 2, n = 10-16 per probe. Probe details can be found in Supplemental Table 4.

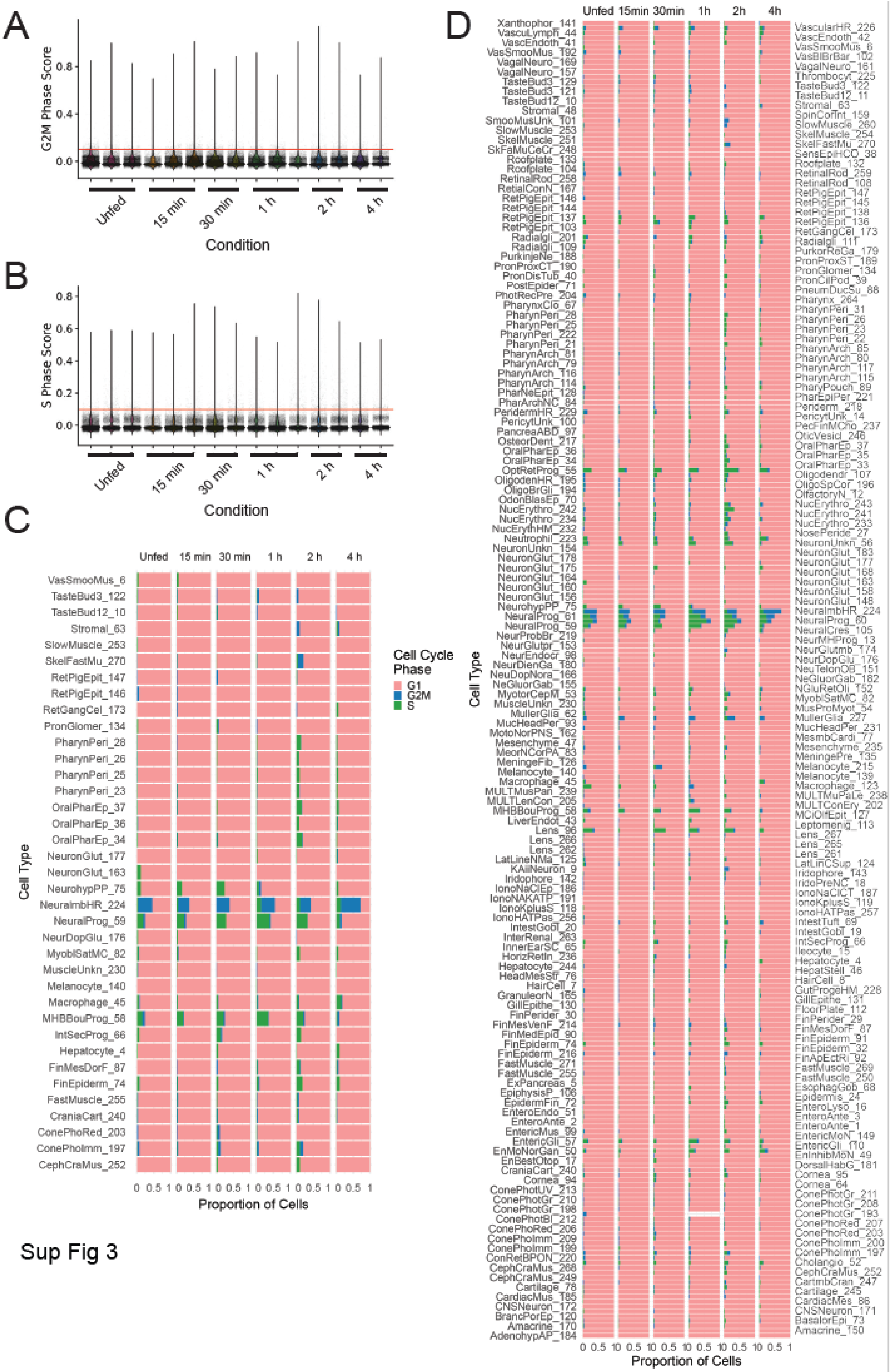

A
G2M Phase Score
0.8
0.4
0.0
Unfed
15 min
30 min
1 h
2 h
4 h
Condition
B
S Phase Score
0.8
0.6
0.4
0.2
0.0
Unfed
15 min
30 min
1 h
2 h
4 h
Condition
C
Unfed
15 min
30 min
1 h
2 h
4 h
Cell Type
VasSmooMus_6
TasteBud3_122
TasteBud12_10
Stromal_63
SlowMuscle_253
SkelFastMu_270
RetPigEpit_147
RetPigEpit_146
RetGangCel_173
PronGlomer_134
PharynPeri_28
PharynPeri_26
PharynPeri_25
PharynPeri_23
OralPharEp_37
OralPharEp_36
OralPharEp_34
NeuronGlut_177
NeuronGlut_163
NeurohypPP_75
NeuralmbHR_224
NeuralProg_59
NeurDopGlu_176
MyoblSatMC_82
MuscleUnkn_230
Melanocyte_140
Macrophage_45
MHBBouProg_58
IntSecProg_66
Hepatocyte_4
FinMesDorF_87
FinEpiderm_74
FastMuscle_255
CraniaCart_240
ConePhoRed_203
ConePhoImm_197
CephCraMus_252
0 0.5 1 0 0.5 1 0 0.5 1 0 0.5 1 0 0.5 1 0 0.5 1
Proportion of Cells
Cell Cycle Phase
G1
G2M
S
D
Unfed
15min
30min
1h
2h
4h
Cell Type
Xanthophor_141
VascuLymph_44
VascEndoth_41
VasSmooMus_192
VagalNeuro_169
VagalNeuro_157
TasteBud3_129
TasteBud3_121
TasteBud12_10
Stromal_48
SmooMusUnk_101
SlowMuscle_253
SkelMuscle_251
SkFaMuCeCr_248
Roofplate_133
Roofplate_104
RetinalRod_258
RetialConN_167
RetPigEpit_146
RetPigEpit_144
RetPigEpit_137
RetPigEpit_103
Radialgli_201
Radialgli_109
PurkinjeNe_188
PronProxCT_190
PronDisTub_40
PostEpider_71
PhotRecPre_204
PharynxClo_67
PharynPeri_28
PharynPeri_25
PharynPeri_222
PharynPeri_21
PharynArch_81
PharynArch_79
PharynArch_116
PharynArch_114
PharNeEpit_128
PharArchNC_84
PeridermHR_229
PericytUnk_100
PancreaABD_97
OsteorDent_217
OralPharEp_36
OralPharEp_34
OptRetProg_55
OligodenHR_195
OligoBrGli_194
OdonBlasEp_70
NucErythro_242
NucErythro_234
NucErythHM_232
Neutrophil_223
NeuronUnkn_154
NeuronGlut_178
NeuronGlut_175
NeuronGlut_164
NeuronGlut_160
NeuronGlut_156
NeurohypPP_75
NeuralProg_61
NeuralProg_59
NeurProbBr_219
NeurGlutpr_153
NeurEndocr_98
NeurDienGa_180
NeuDopNora_166
NeGluorGab_155
MyotorCepM_53
MuscleUnkn_230
MullerGlia_62
MucHeadPer_93
MotoNorPNS_162
Mesenchyme_47
MeorNCorPA_83
MeningeFib_126
Melanocyte_140
Macrophage_45
MULTMusPan_239
MULTLenCon_205
MHBBouProg_58
LiverEndot_43
Lens_96
Lens_266
Lens_262
LatLineNMa_125
KAiiNeuron_9
Iridophore_142
IonoNaClEp_186
IonoNAKATP_191
IonoKplusS_118
IonoHATPas_256
IntestGobl_20
InterRenal_263
InnerEarSC_65
HorizRetIn_236
Hepatocyte_244
HeadMesStr_76
HairCell_7
GranuleorN_165
GillEpithe_130
FinPerider_30
FinMesVenF_214
FinMedEpid_90
FinEpiderm_74
FinEpiderm_216
FastMuscle_271
FastMuscle_255
ExPancreas_5
EpiphysisP_106
EpidermFin_72
EnteroEndo_51
EnteroAnte_2
EntericMus_99
EntericGli_57
EnMoNorGan_50
EnBestOtop_17
CraniaCart_240
Cornea_94
ConePhotUV_213
ConePhotGr_210
ConePhotGr_198
ConePhotBl_212
ConePhoRed_206
ConePhoImm_209
ConePhoImm_199
ConRetBPON_220
CephCraMus_268
CephCraMus_249
Cartilage_78
CardiacMus_185
CNSNeuron_172
BrancPorEp_120
Amacrine_170
AdenohypAP_184
VascularHR_226
VascEndoth_42
VasSmooMus_6
VasBlBrBar_102
VagalNeuro_161
Thrombocyt_225
TasteBud3_122
TasteBud12_11
Stromal_63
SpinCorInt_159
SlowMuscle_260
SkelMuscle_254
SkelFastMu_270
SensEpiHCO_38
Roofplate_132
RetinalRod_259
RetinalRod_108
RetPigEpit_147
RetPigEpit_145
RetPigEpit_138
RetPigEpit_136
RetGangCel_173
Radialgli_111
PurkorReGa_179
PronProxST_189
PronGlomer_134
PronCilPod_39
PneumDucSu_88
Pharynx_264
PharynPeri_31
PharynPeri_26
PharynPeri_23
PharynPeri_22
PharynArch_85
PharynArch_80
PharynArch_117
PharynArch_115
PharyPouch_89
PharEpiPer_221
Periderm_218
PericytUnk_14
PecFinMCho_237
OticVesicl_246
OralPharEp_37
OralPharEp_35
OralPharEp_33
Oligodendr_107
OligoSpCor_196
OlfactoryN_12
NucErythro_243
NucErythro_241
NucErythro_233
NosePeride_27
NeuronUnkn_56
NeuronGlut_183
NeuronGlut_177
NeuronGlut_168
NeuronGlut_163
NeuronGlut_158
NeuronGlut_148
NeuralmbHR_224
NeuralProg_60
NeuralCres_105
NeurMHProg_13
NeurGlutmb_174
NeurDopGlu_176
NeuTelonOB_151
NeGluorGab_182
NGluRetOli_152
MyoblSatMC_82
MusProMyot_54
MullerGlia_227
MucHeadPer_231
MesmbCardi_77
Mesenchyme_235
MeningePre_135
Melanocyte_215
Melanocyte_139
Macrophage_123
MULTMuPaLe_238
MULTConEry_202
MCiOlfEpit_127
Leptomenig_113
Lens_267
Lens_265
Lens_261
LatLinCSup_124
Iridophore_143
IridoPreNC_18
IonoNaClCT_187
IonoKplusS_119
IonoHATPas_257
IntestTuft_69
IntestGobl_19
IntSecProg_66
Ileocyte_15
Hepatocyte_4
HepatStell_46
HairCell_8
GutProgeHM_228
GillEpithe_131
FloorPlate_112
FinPerider_29
FinMesDorF_87
FinEpiderm_91
FinEpiderm_32
FinApEctRi_92
FastMuscle_269
FastMuscle_250
EsophagGob_68
Epidermis_24
EnteroLyso_16
EnteroAnte_3
EnteroAnte_1
EntericMoN_149
EntericGli_110
EnInhibMoN_49
DorsalHabG_181
Cornea_95
Cornea_64
ConePhotGr_211
ConePhotGr_208
ConePhotGr_193
ConePhoRed_207
ConePhoRed_203
ConePhoImm_200
ConePhoImm_197
Cholangio_52
CephCraMus_252
CartmbCran_247
Cartilage_245
CardiacMes_86
CNSNeuron_171
BasalorEpi_73
Amacrine_150
0 0.5 1 0 0.5 1 0 0.5 1 0 0.5 1 0 0.5 1 0 0.5 1
Proportion of Cells


Sup Fig 3

**Supplemental Figure 3: HLM feeding impacts cell cycle phase in only a few clusters**

A, B) Violin plots by sample of S Phase (A) and G2M Phase (B) scores generated by the Seurat scoring tool. Red line is at the threshold of 0.1 for calling a cell as within that phase. C, D) Proportions of nuclei in each cluster that fall into each cell cycle phase. Changes in proportion were determined by Propeller[78] using the arcsin transformation, with Benjamini-Hochberg adjusted p-value $\leq 0.05$ for one or more of the phases considered significant. C) 37 clusters with significant changes in proportion. D) Shows all clusters in alphabetical order with cluster labeled on alternating sides of the graph.

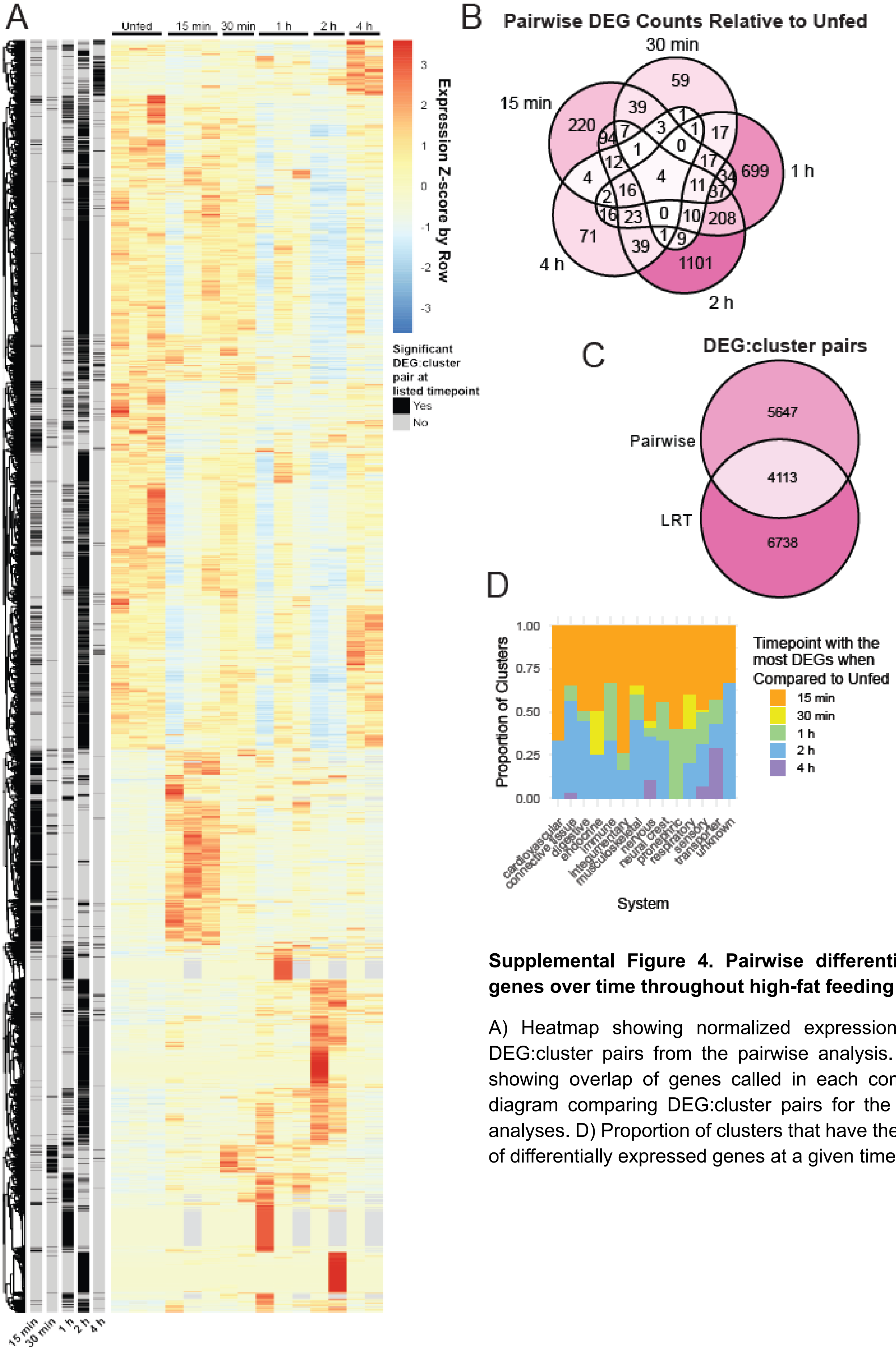


**Supplemental Figure 4. Pairwise differential expression of genes over time throughout high-fat feeding time course**

A) Heatmap showing normalized expression of all significant DEG:cluster pairs from the pairwise analysis. B) Venn Diagram showing overlap of genes called in each comparison. C) Venn diagram comparing DEG:cluster pairs for the LRT and pairwise analyses. D) Proportion of clusters that have their maximal number of differentially expressed genes at a given timepoint.

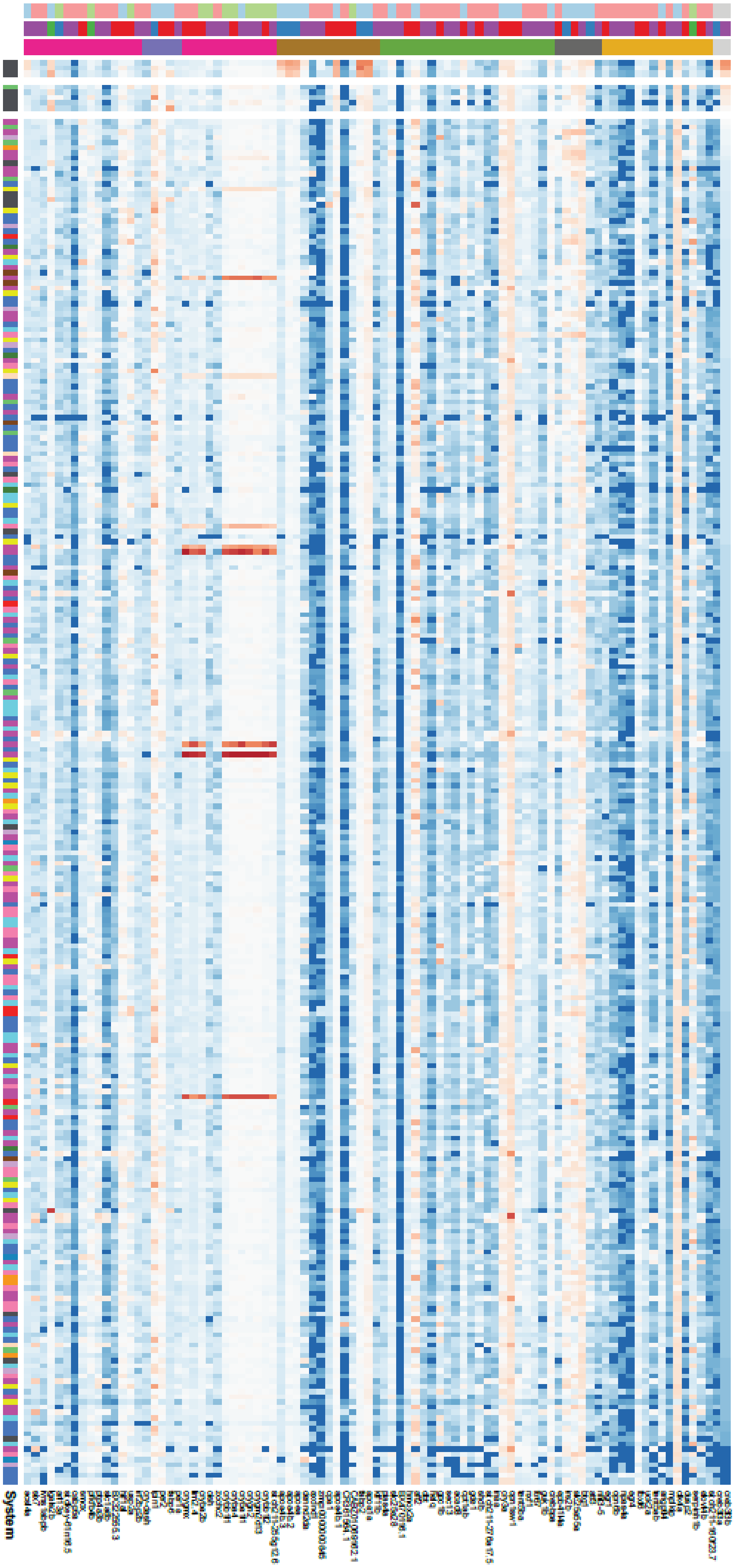


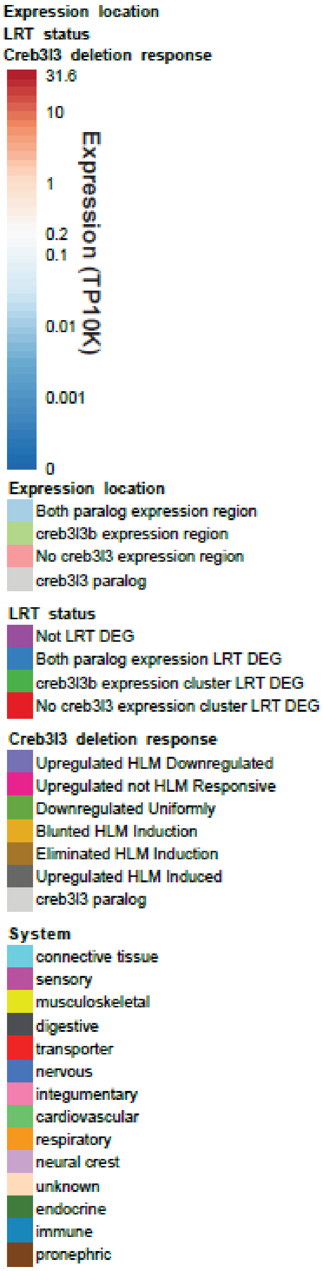


**Supplemental Figure 5: Expression of putative Creb3l3 targets in snRNA-seq clusters**

Heatmap of TP10K expression values of each putative Creb3l3 target as well as the *creb3l3* paralogs in every cluster of the atlas. The clusters are sorted in order of decreasing *creb3l3b* expression with breaks after the three clusters (EnteroAnte-1, EnteroAnte-2, EnteroAnte-3) that express both paralogs with TP10K > 0.2 and after the other *creb3l3b*-expressing clusters (Hepatocyte-4, CardiacMus-185, Colangio-52, EnBestOtop-17, Ileocyte-15).

### Supplemental Table 1: Details of Collected Samples

| | | | Unfiltered from Cell Ranger | | | | Values in Final Atlas | | |
|---|---|---|---|---|---|---|---|---|---|
| Original Identifier | Condition | Feeding Length | # of Cells | Median UMI/Cell | Median Genes/ Cell | Total Genes Detected | # of Cells | Median Gene/ Cell | Median UMI/Cell |
| MB4 | t0-UF | Unfed | 15,313 | 1,137 | 663 | 26,157 | 13,767 | 642 | 1,084 |
| MB6 | t0-UF | Unfed | 17,941 | 1,484 | 789 | 26,334 | 16,173 | 762 | 1,382 |
| MB11 | t0-UF | Unfed | 10711 | 1,179 | 706 | 26,030 | 9,745 | 695 | 1,123 |
| MB24 | t1-15HF | 15 min | 7,143 | 1,405 | 787 | 25,654 | 6,288 | 774 | 1,231.50 |
| MB25 | t1-15HF | 15 min | 13,755 | 1,575 | 862 | 26,395 | 12,296 | 821 | 1,404.50 |
| MB26 | t1-15HF | 15 min | 17,831 | 1,532 | 842 | 26,395 | 15,861 | 816 | 1,424 |
| MB5 | t2-30HF | 30 min | 18,729 | 1,660 | 911 | 26,450 | 17,268 | 887 | 1,579 |
| MB9 | t2-30HF | 30 min | 14,360 | 1,288 | 738 | 26,208 | 12,890 | 716 | 1,210 |
| MB10 | t3-60HF | 1 h | 8,919 | 1,165 | 697 | 26,675 | 8,077 | 677 | 1,086 |
| MB13 | t3-60HF | 1 h | 12,949 | 1,325 | 767 | 26,242 | 11,788 | 749 | 1,265 |
| MB23 | t3-60HF | 1 h | 13,595 | 1,893 | 967 | 26,291 | 11,877 | 949 | 1,705 |
| MB12 | t4-120HF | 2 h | 11,343 | 1,306 | 771 | 26,083 | 10,467 | 747 | 1,241 |
| MB15 | t4-120HF | 2 h | 15,084 | 1,118 | 670 | 26,204 | 13,802 | 653 | 1,063 |
| MB14 | t5-240HF | 4 h | 12,054 | 1,335 | 740 | 26,096 | 10,942 | 725 | 1,257.50 |
| MB16 | t5-240HF | 4 h | 13,218 | 912 | 532 | 25,846 | 11,153 | 521 | 837 |
| | | Totals | 202,945 | 1,372 | 769 | 26,675 | 182,394 | 749 | 1,279 |

### Supplemental Table 3: Description of Atlas Metadata

| Metadata Class | Description |
| --- | --- |
| orig.ident | Identifier of the sample from sequencing core (MB4) |
| nCount_RNA | Number of RNA reads identified in the cell |
| nFeature_RNA | Number of RNA features (genes) identified in the cell |
| sample_name | Sample identifier with condition information (t0-sample1_UF) |
| condition | Feeding state (t0_UF, t1_15HF, t2_30HF, t3_60HF, t4_120HF, t5_240HF) |
| percent.mt | Percent of reads in the cell coming from mitochondrial genes |
| nFeature_RNA_M3MAD | Upper limit on features used for QC |
| nCount_RNA_M3MAD | Upper limit on read counts used for QC |
| integrated_snn_res.20 | Cluster numbers from resolution 20 clustering by seurat |
| seurat_clusters | See integrated_snn_res.20 |
| tree_clusters | Position of the cluster in the phylogeny of clusters, used in paper figures |
| system | System names |
| tissue | Tissue name |
| cell_type_general | Cell type for the cluster |
| cell_type_cluster | cell_type_general with the tree_clusters number on the end |
| short_cell_type | 10 character or less cell type name |
| short_cell_type_cluster | short_cell_type with the tree_clusters number on the end |
| seurat_cell_type_cluster | cell_type_general with the seurat_clusters number on the end |
| seurat_short_cell_type_cluster | short_cell_type with the seurat_clusters number on the end |
| S.Score | Seurat assigned score for S phase genes in that cell |
| G2M.Score | Seurat assigned score for G2M phase genes in that cell |
| Cell_cycle_phase | Cell cycle phase (G1, S, G2M) |
